# Molecular diversity and evolutionary dynamics of capsule-associated loci in *Klebsiella pneumoniae* ST307

**DOI:** 10.64898/2026.11.29.769916

**Authors:** Frank Chilombolwa Nyondo, Annisa Wening Maharani Putri, Ewurabena S. Ampong, Nik Zahirah, Sody Munsaka

## Abstract

2.

*Klebsiella pneumoniae* sequence type 307 (ST307) is a globally disseminated high-risk lineage in which the KL102 capsule locus is highly conserved, but its functional integrity and evolutionary disruption remain poorly characterised. We analysed 1,505 publicly available ST307 genomes to define KL102 alterations, their mutational contexts and phylogenetic origins, and to assess variation in the second putative polysaccharide locus CP2/CPS2. KL102 occurred in 1,503 genomes, of which 221 (14.7%) were predicted by Kaptive to be capsule-null. A Zambian lineage carrying a 661-bp *wbaP–wzy* deletion accounted for 176 (79.6%) of these genomes. Across the population, we identified 93 distinct KL102 alterations, including structural deletions, frameshift indels, homopolymer contractions and nonsense substitutions. Outside the Zambian lineage, predicted capsule-null genomes showed marked molecular heterogeneity, with disruptive lesions concentrated in *wbaP* and *wzc*.

Homopolymer-associated deletions were enriched relative to random expectation, and phylogenetic reconstruction supported both recurrent acquisition and shared inheritance of selected lesions. Predicted capsule-null status was not significantly associated with specimen source. CP2/CPS2 was detected in all KL102 genomes and was substantially less diverse than KL102, but homopolymer-length variation in CDS12 generated predicted premature truncations and showed distinct phylogenetic distributions. These findings demonstrate that conserved capsule-locus identity can conceal extensive variation in biosynthetic integrity. Capsule disruption in ST307 arises through multiple mutational processes and can persist within related lineages, highlighting the need to assess gene integrity alongside locus typing when interpreting capsule biology and evaluating capsule-targeted interventions.

**Impact statement:** *Klebsiella pneumoniae* is an important cause of hospital infections and is becoming harder to treat because some strains resist multiple antibiotics. A sugar-rich outer coating, called the capsule, normally helps this bacterium survive in people and avoid immune defences. However, bacteria carrying the same capsule type may differ because the genes needed to build the capsule can be damaged. We examined 1,505 genomes from the globally distributed, drug-resistant ST307 lineage. Although almost all carried the KL102 capsule locus, we found 93 distinct genetic changes that could affect capsule production. These included large deletions, small insertions or deletions, and mutations that prematurely stop protein production. Some changes arose independently in unrelated bacteria, whereas others were inherited and persisted within related groups. A major Zambian lineage carried the same deletion, but capsule disruption was also found in strains from other countries and specimen types. We also identified important variation in a second surface-polysaccharide locus, CP2/CPS2. Our findings show that naming a capsule locus does not necessarily reveal whether it can produce a complete capsule. Checking the integrity of capsule genes could improve surveillance and help researchers more accurately assess vaccines, viruses that infect bacteria and other treatments that target the bacterial surface.

**Data summary:** *Klebsiella pneumoniae* ST307 isolate records and associated accession identifiers were obtained from the Institut Pasteur BIGSdb-Pasteur database (https://bigsdb.pasteur.fr/klebsiella/). Corresponding genome assemblies and sequencing reads were retrieved from the European Nucleotide Archive (ENA; https://www.ebi.ac.uk/ena/browser/). Genome accessions and associated metadata for the 1,505 genomes retained in the study are provided in Supplementary Table S1. The complete retrieval manifest for all 1,506 screened genomes, including BioSample accessions, ENA assembly-analysis accessions, original assembly download URLs, available sequencing-run identifiers and inclusion or exclusion status, is provided in 01_genome_accessions.tsv within the ST307_01_Genomes_and_references.zip archive deposited in Figshare.

The reference sequences for the KL102 capsule biosynthesis locus (AB371290.1), Cp2/CPS2 locus (KY271410.1) and K. pneumoniae ST307PT04 chromosome (CP022916.1) are available in GenBank (https://www.ncbi.nlm.nih.gov/nuccore/).

Supporting datasets and annotated analytical scripts are deposited in Figshare (https://doi.org/10.6084/m9.figshare.35146846), organised into five collections covering genome accessions and reference sequences, molecular and specimen-source data, phylogenetic and evolutionary analyses, analytical code and workflow documentation, and technical validation evidence. Additional analytical results are presented in Supplementary Tables S2–S7 and Supplementary Figs S1–S3.

## 5. Introduction

*Klebsiella pneumoniae* is a significant opportunistic pathogen, with its clinical relevance heightened by the global spread of multidrug-resistant lineages. Notably, sequence type 307 (ST307) has emerged as a high-risk clone linked to the dissemination of extended-spectrum β-lactamases and carbapenem resistance.^1–4^

The polysaccharide capsule is a key determinant of *K. pneumoniae* virulence, providing protection against complement-mediated killing and phagocytosis.^5–7^ Capsule biosynthesis is primarily encoded by the chromosomal capsule synthesis locus (K locus), which contains genes responsible for polysaccharide initiation, repeat-unit assembly, polymerisation, export, and surface attachment. Disruption of specific components within this pathway can result in distinct biological outcomes.^8,9^ While capsule deficiency often reduces virulence, it has also been linked to increased urinary tract persistence, resistance to capsule-dependent bacteriophages, and, in certain genetic backgrounds, enhanced resistance to complement-mediated killing.^10–12^

Advances in whole-genome sequencing have facilitated the characterisation of capsular diversity in *K. pneumoniae* by enabling the identification of capsule biosynthesis loci from genomic data. One such bioinformatics tool is Kaptive, which identifies K loci by comparing genome assemblies to a curated reference database.^8^ However, identifying a K locus does not confirm its functional integrity, as mutations in essential biosynthesis genes may impair or abolish capsule production without affecting the assignment of the corresponding K-locus type. To address this limitation, the phenotype prediction framework in Kaptive 3 integrates established genotype–phenotype relationships, allowing for the identification of genomes predicted to be capsule-null. Although this approach enables population-level investigation of capsule disruption, it does not capture the complete range of genetic lesions, their mechanisms of formation, or their evolutionary histories. Additionally, potentially disruptive alterations may exist in genomes not predicted to be capsule-null.^13^

Unlike other globally disseminated high-risk lineages, such as ST11 and ST258, which display capsular locus diversity and recombination-mediated capsule switching, ST307 demonstrates notable conservation of capsular locus identity, with KL102 predominating in geographically diverse populations.^1,2,14^ However, this conservation does not always correspond to preservation of functional integrity. Prior studies have reported insertion sequence (IS)-associated disruptions of KL102, including ISKpn7-mediated gene disruption and ISKpn14-associated deletion of several capsule biosynthesis genes.^1,15^ More recently, Phillips et al.^16^ reported a 661-bp deletion that truncates two key capsule biosynthesis genes: *wbaP*, which encodes the phosphoglycosyltransferase that initiates capsular polysaccharide repeat-unit synthesis, and *wzy*, which encodes the polymerase that links these repeat units.^9,17^ This deletion was identified in a major ST307 lineage associated with neonatal bloodstream infections in Zambia. Although these isolates retain KL102 identity, they were predicted to be capsule-null. Further investigation found no detectable IS elements at or within 5 kb of the deletion breakpoint, leaving the molecular mechanism, geographical origin, and evolutionary history unresolved.^18^

Although non-IS-mediated mechanisms of capsule disruption have been reported in *K. pneumoniae*, the full range of lesions associated with predicted capsule loss in ST307 is not well characterised.^11,19–21^ Comparable capsule-loss and mucoid-to-non-mucoid transitions have arisen through diverse mutations during clinical infection, phage selection and within-host evolution.^19–21^ Specifically, the relative contributions of various mutational processes, the impact of repetitive-sequence architecture, and the distribution of lesions across capsule biosynthesis genes remain unclear. Additionally, it is unknown whether identical disruptive lesions arise independently or are inherited through shared ancestry within this lineage. Addressing these questions is essential for elucidating the molecular mechanisms and evolutionary processes underlying capsule disruption.

ST307 also carries a second putative polysaccharide-biosynthesis locus, referred to here as CP2/CPS2 (CP2).^1,2^ Its retention among Zambian isolates with the 661-bp KL102 deletion has prompted the possibility of functional compensation.^16,18^ However, CP2 internal variation, predicted coding integrity and relationship to KL102 disruption remain poorly characterised.

Motivated by the unresolved origin and mechanism of the previously reported 661-bp deletion, we investigated predicted capsule loss in 1,505 geographically diverse ST307 genomes. We integrated molecular, phylogenetic and epidemiological analyses to characterise KL102 lesions, examine their sequence contexts, distribution and evolutionary histories, and assess Cp2 variation and predicted integrity in relation to KL102 disruption.

## 6. Methods

### 6.1. Genome collection and study design

Publicly available *Klebsiella pneumoniae* ST307 genomes were identified through the Institut Pasteur Klebsiella BIGSdb and confirmed using multilocus sequence typing assignments.^22^ Assemblies available through October 2026 were reconciled across accessions and retrieved from the European Nucleotide Archive (ENA); the ENA portal API linked sequencing runs to samples. Of 2,274 isolate records, 1,506 assemblies were retrievable. Records without validated assemblies, including 199 failed GCA accessions, were excluded. We also excluded SAMEA9449373 because 47.24% of the phylogenetic sequence was missing, leaving 1,505 genomes.

We standardised genome identifiers across datasets and retained the country of isolation, collection year and specimen source where available. SAMN19729995 and SAMN19729996 were retained as French based on archived master metadata, pending verification of the original provenance. We recorded missing or uninformative values as unknown (Supplementary Table S1).

### 6.2. Capsule locus typing and analytical populations

K-locus identity and capsule-null predictions were determined with Kaptive v3.2.1 and the *Klebsiella pneumoniae* species complex K-locus database installed for the analysis.^8,13^ Kaptive applied locus-specific phenotype rules and the default 95% protein-coverage threshold; partial genes at contig boundaries were not scored as truncated. We separately checked for absent expected genes because complete absence may not trigger a capsule-null prediction.

We restricted most comparisons to KL102 genomes to minimise differences in biosynthesis gene content across K loci, but retained genomes with other K loci in the global phylogeny. We defined three KL102 groups: predicted capsule-null genomes carrying the previously described 661-bp *wbaP–wzy* deletion, other predicted capsule-null genomes, and genomes not predicted to be capsule-null.

We analysed the predominant deletion-associated lineage separately so it would not dominate estimates of lesion diversity or recurrence. We excluded the entire Zambian cohort from formal specimen-source comparisons to limit the influence of intensive sampling of neonatal bloodstream infections. Throughout, capsule status denotes a genomic prediction, not an experimentally confirmed phenotype.

### 6.3. Identification and characterisation of KL102 alterations

We used the 21,217-bp KL102 locus (17 annotated coding sequences) in the ST307 reference chromosome CP022916.1 for comparisons. We examined Kaptive-reported gene truncations and locus-length discrepancies by aligning sequences and comparing coding regions, using minimap2 as needed.^19^ We defined alterations by locus-relative coordinates, nucleotide changes, indel lengths and predicted coding consequences. We classified coding insertions or deletions (indels) whose lengths were not divisible by three as frameshifts and substitutions that introduced premature stop codons as nonsense mutations.

For ancestral-state reconstruction, we selected 33 markers: 16 nonsense substitutions, 14 indels, two homopolymer-associated markers and the 661-bp deletion. Broader screening and reconciliation of gene-associated alterations yielded 93 distinct markers for population-wide comparisons. We calibrated the 14 targeted indel markers against 23 previously characterised allele observations.

We classified calls as alternative (ALT), reference (REF), other (OTHER), unresolved (UNKNOWN), or unconfirmed alternative (NOT_CONFIRMED_ALT). We did not treat unresolved or unconfirmed calls as REF and retained all confirmed alterations in genomes with multiple lesions (Supplementary Table S3).

We assigned alterations to affected genes and their biosynthetic functions, counting each multigene deletion once per affected gene. We tallied distinct markers, gene-associated observations and unique carrier genomes separately. We compared gene-specific distributions by capsule status and repeated the comparisons excluding the 661-bp deletion alone and then all large structural deletions.

Nucleotide diversity (π), defined as the mean pairwise nucleotide difference per callable site, was estimated from reference-aligned sequences across all KL102 genomes and within each capsule-status group. We retained positions callable in at least 95% of the relevant population and excluded missing or ambiguous calls.

### 6.4. Investigation of potential mutational mechanisms

We characterised structural deletions by size, reference-coordinate boundaries, junction sequence and affected genes. We treated overlapping deletions with distinct boundaries or junctions as separate signatures and checked junctions for repeats consistent with repeat-associated deletion. We screened nine representative genomes (eight structural-deletion signatures) using ISEScan^20^ for insertion sequences (IS) overlapping deletion junctions or within 5 kb on either side. At contig boundaries, we screened only the available contiguous sequence.

For KL102 coding sequences, we recorded gene length and GC content and calculated homopolymer counts and densities (tracts per kilobase) at minimum tract lengths of 5 and 7 identical nucleotides. We checked whether 25 small deletion signatures overlapped or lay within five nucleotides of qualifying homopolymers. We estimated expected proximity counts by randomising within genes (5,000 simulations; seed 307102) and assessed enrichment (observed-to-expected ratio) using an upper-tail Monte Carlo probability. We used model-based tail probabilities to assess gene-specific contributions and ran a sensitivity analysis excluding *gtr306*.

To investigate potential assembly artefacts, we aligned original paired-end reads from four *wbaP* homopolymer-contraction carriers and four reference-allele genomes to CP022916.1 using BWA-MEM and processed them with SAMtools.^21,22^ We classified fragments spanning the tracts at KL102 positions 8,689 and 8,787 by allele length, with minimum mapping and base qualities of 30 and 20, respectively. We required matching 12-nucleotide flanks on both sides of each tract and tested eight-nucleotide flanks in a sensitivity analysis.

### 6.5. Phylogenomic reconstruction and recombination masking

We generated reference-coordinate alignments using split k-mer analysis (SKA2 v0.5.1; k = 31) against the 5,328,896-bp ST307 chromosome CP022916.1.^27^ We retained positions callable in at least 95% of genomes but excluded KL102 and approximately 5 kb on either side to avoid using the focal locus to infer the phylogeny.

We identified putative homologous recombination with Gubbins.^28^ To limit computation, we analysed 54 overlapping panels for up to 32 iterations. Each genome was assigned to one primary panel; calls from that panel were projected to reference coordinates and used to mask the genome in the global alignment, while related genomes provided phylogenetic context.

Maximum-likelihood phylogenies were inferred with IQ-TREE 2 v2.4.0 under GTR+ASC.^29,30^ Branch support used 1,000 ultrafast-bootstrap and SH-aLRT replicates.^31,32^ Likelihood-based site-concordance factors used 100 quartets per branch and were interpreted with decisive-site counts.^33,34^ Masked and matched-position unmasked topologies were compared using shared internal bipartitions and Robinson–Foulds distances.^35^

We midpoint-rooted the recombination-masked phylogeny for downstream analyses. To test sensitivity to root placement, we used three ST5994 outgroup genomes (GCF_052373055.2, GCA_021958885.1, and GCA_059259025.1) and a subset of 163 ST307 genomes, excluding recombination-associated regions and KL102. We also ran an ingroup-only analysis under the non-reversible model UNREST+FO+G4 and assessed root support with rootstrap analysis.^36^

### 6.6. Evolutionary reconstruction and recurrence of KL102 lesions

We used ancestral-state reconstruction and carrier-clade mapping to distinguish independent acquisitions from shared inheritance. First, we reconstructed ancestral allele states for the 33 priority markers on the midpoint-rooted, recombination-masked phylogeny using Sankoff maximum parsimony.^37^ We coded reference and confirmed alternative alleles as distinct states and left uncertain calls unresolved. We applied symmetric transition costs and retained all equally parsimonious assignments, distinguishing transitions required in every optimal reconstruction from those present in only some.

For selected lesions, we examined the reconstructed allele state at the carriers’ most recent common ancestor (MRCA) alongside descendant and neighbouring genotypes. Distinct carrier groups descending from a reference-state ancestor suggested independent acquisitions, whereas an alternative allele reconstructed in a common ancestor supported shared inheritance. We left ambiguous ancestral states and acquisition branches unresolved; these inferences were conditional on root placement.

Second, we assessed recurrence by mapping each of the 92 markers remaining after exclusion of the predominant 661-bp deletion onto the same phylogeny. Under strict criteria, carrier groups were maximal clades consisting only of confirmed ALT carriers. The permissive sensitivity analysis allowed unresolved calls (including NOT_CONFIRMED_ALT) within groups, but REF and OTHER calls prevented grouping in both analyses.

We treated each group as a putative acquisition, assuming a reference ancestral state and no unobserved reversions within the group. We classified groups as single-carrier or multi-carrier (two or more genomes). We counted identical carrier sets only once across markers when tallying multi-carrier groups and estimating the proportion of alteration-positive genomes in those groups. We repeated comparisons by capsule status after excluding the largest multi-carrier group from each population.

### 6.7. Geographical and clinical specimen-source analyses

Geographical, temporal, and specimen-source distributions were examined using genome-associated metadata. Specimen sources were harmonised into urine, blood, respiratory, gastrointestinal, wound/tissue, other recorded, and unknown categories.

Formal specimen-source comparisons were limited to KL102 genomes outside the Zambian cohort. Predicted capsule-null proportions were calculated using the total number of genomes within each specimen category as the denominator. Associations across the five principal specimen categories were evaluated using a fixed-margin conditional Monte Carlo test (100,000 simulated contingency tables). Blood- and urine-derived genomes were further compared using a two-sided Fisher’s exact test. Specimen-source distributions of selected multi-carrier groups were examined alongside nearby phylogenetic comparators lacking the focal alterations. Specimen sources were not considered independently verified clinical diagnoses.

### 6.8. CP2/CPS2 sequence variation and relationship with KL102 disruption

The 14,020-bp CP2/CPS2 reference sequence KY271410.1, containing 12 annotated coding sequences, was used to identify homologous assembly sequences with BLASTN.^1,38^ Near-complete matches required at least 95% reference coverage on one contig and at least 95% nucleotide identity; substantial matches across multiple contigs were classified as fragmented. Nucleotide diversity was estimated as for KL102, with conflicting nucleotide assignments across overlapping assembly segments masked. Coding integrity was assessed from sequence lengths, indels and premature termination codons.

Targeted characterisation focused on CDS12, a putative UDP-phosphate glucose phosphotransferase. The KY271410.1 sequence and its chromosomal homologue in CP022916.1 were compared to reconcile orientation, coding boundaries, and homopolymer length. Corresponding coding sequences were translated to assess predicted protein lengths and premature termination positions.

Selected assembly-derived genotypes were assessed using original sequencing reads and the mapping and quality-filtering procedures described in Section 6.4. Allele-supporting fragments and local depth were determined, and nonredundant datasets were retained following sequence and read fingerprint comparisons.

CDS12 genotypes were mapped onto the recombination-masked phylogeny and integrated with epidemiological metadata. Allele-associated groups were evaluated using shared bipartitions, monophyletic group membership and neighbouring genotypes, with robustness assessed across masked, matched-position unmasked and branch-supported phylogenies.

Predicted capsule-null proportions were compared between the principal G7-associated group and other KL102 genomes, before and after excluding carriers of the predominant 661-bp deletion.

### 6.9. Statistical analysis and data visualisation

Counts and proportions used denominators appropriate to each analytical population, distinguishing genome-, marker-, gene- and carrier-group measures. Statistical significance was defined as P < 0.05 for the specified tests. Custom scripts supported sequence interrogation, allele reconciliation, metadata integration and statistical analysis. Genomic locus architecture was visualised in Python v3.11.15 using pyGenomeViz v1.7.0 and Matplotlib v3.11.0.^39^ Comparative genomic and phylogenetic visualisations were generated in R v4.5.3 using ggplot2 v4.0.3,^40^ ggtree v4.0.5,^41^ and ape v5.8-1.^42^ Multipanel figures were assembled with patchwork v1.3.2.^43^

## 7. Results

### 7.1. Distribution and nucleotide diversity of capsule-associated loci in ST307

The final dataset comprised 1,505 quality-controlled *Klebsiella pneumoniae* ST307 genomes, including 189 from Zambia and 1,316 from elsewhere. KL102 was identified in 1,503 genomes (99.9%), while the remaining two carried KL64 and KL107 (Supplementary Table S1).

Kaptive classified 221 of the 1,503 KL102 genomes (14.7%) as predicted capsule-null. Within the Zambian cohort, 176 of 189 genomes (93.1%) carried the previously reported 661-bp *wbaP–wzy* deletion and were predicted to be capsule-null. In contrast, only 45 of the 1,316 non-Zambian genomes (3.4%) were predicted to be capsule-null, and none carried this deletion. The Zambian deletion-associated lineage therefore accounted for 79.6% (176/221) of all predicted capsule-null genomes.

Across the KL102 population, 647 of the 19,610 reference positions callable in at least 95% of genomes were variable, yielding a nucleotide diversity (π) of 8.57 × 10. Diversity was markedly lower among the 176 deletion carriers, with only five variable positions across 20,555 callable sites (π = 2.77 × 10).

Sequences homologous to the 14,020-bp Cp2 reference locus were identified in all 1,503 KL102 genomes. Masking conflicting nucleotide assignments in eight of the 25 genomes with fragmented matches reduced Cp2 diversity from 1.70 × 10 to 1.62 × 10 (109 variable positions across 14,019 callable sites). Following masking, KL102 exhibited approximately 5.3 times the nucleotide diversity of Cp2 (Supplementary Table S2). The annotated genomic organisation of both reference loci is shown in Fig. 1a, b.

**Fig. 1.**
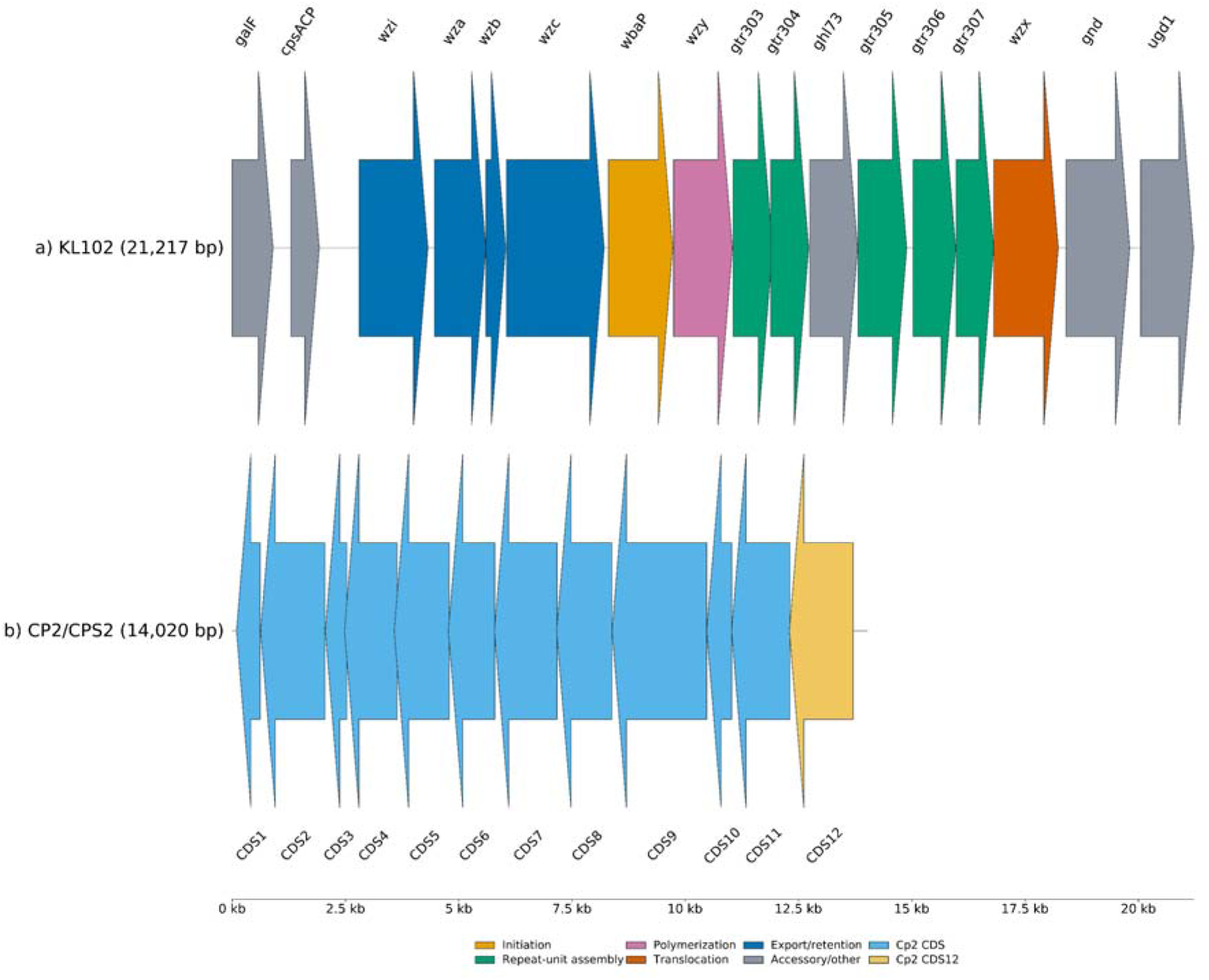
Genomic architecture of the KL102 and Cp2/CPS2 loci in *Klebsiella pneumoniae* sequence type 307 (ST307). **(a)** Organisation of the 21,217-bp KL102 capsular polysaccharide biosynthesis locus, showing 17 annotated coding sequences (CDSs). Genes are colour-coded according to their annotated or predicted functional roles in capsule biosynthesis and organisation: initiation (orange-yellow), repeat-unit assembly (green), polymerisation (purple), translocation (orange), export and surface retention (dark blue), and accessory or other functions (grey). **(b)** Organisation of the 14,020-bp Cp2/CPS2 locus (GenBank accession KY271410.1), showing 12 annotated CDSs. CDSs are shown in light blue, with CDS12 highlighted in yellow to distinguish the gene examined in targeted sequence analyses. In both panels, gene arrows indicate the annotated transcriptional orientation, and arrow lengths are proportional to CDS lengths. Both loci are displayed using the same nucleotide scale, with positions expressed in kilobases (kb).

### 7.2 Molecular spectrum and predicted consequences of KL102 lesions

Sequence analysis identified diverse genetic alterations affecting genes involved in capsule initiation, repeat-unit biosynthesis, translocation, polymerisation, export and surface attachment. The expanded screening panel comprised 93 distinct KL102 alterations: eight structural deletions, two homopolymer-associated indels, 32 small frameshift deletions, six small insertions, one small in-frame deletion and 44 nonsense substitutions (Supplementary Table S3). Across the study population, 313 alteration occurrences were recorded, each representing the detection of a particular alteration in one genome.

Unlike the Zambian deletion-associated lineage, the 45 predicted capsule-null genomes outside Zambia exhibited considerable molecular heterogeneity. Of these, 42 carried 33 distinct alterations, accounting for 55 occurrences, while no screened alteration was confirmed in the remaining three genomes.

Genetic alterations were also detected in 74 of the 1,282 KL102 genomes not predicted to be capsule-null, comprising 61 distinct alterations and 82 occurrences. This comparator population included both Zambian and non-Zambian genomes. Some alterations were shared between capsule-status groups, while individual genomes occasionally carried multiple alterations.

#### 7.2.1 Structural deletions affect different combinations of capsule-biosynthesis genes

The 661-bp deletion affecting *wbaP* and *wzy*, previously described in Zambian ST307 isolates, was identified in 176 genomes, all sharing identical boundaries at KL102 reference positions 9,494–10,154.^16^ Previous analysis detected no insertion sequences (IS) overlapping or within 5 kb of the deletion breakpoint.^18^ Examination of the junction sequence in the present study revealed no direct-repeat arrangement consistent with simple repeat-mediated deletion. Although short repeats were present in the flanking regions, none coincided with the deletion boundaries.

Other structural deletions occurred outside the predominant deletion-associated lineage. A 1,900-bp deletion spanning KL102 positions 8,255–10,154 encompassed the entire 661-bp region and extended further into *wbaP*. Unlike the 661-bp lesion, this deletion exhibited a short repeat compatible with repeat-mediated deletion.

Additional alterations included a 4.52-kb deletion shared by two genomes and deletions of approximately 4.86 and 6.86 kb in other genetic backgrounds. These affected different combinations of genes involved in capsule initiation, repeat-unit assembly, polymerisation and export.

Screening nine representative genomes encompassing all eight structural-deletion signatures identified 29–54 IS elements per genome. However, none overlapped the deletion junctions or occurred within the available flanking sequences of up to 5 kb on either side. Six genomes had complete 5-kb flanks; three had one shorter flank (1,704–3,748 bp) (Supplementary Table S4).

#### 7.2.2 Homopolymer contractions and other short indels affect multiple KL102 genes

Two single-nucleotide contractions were identified within adenine homopolymers of *wbaP*, which encodes a phosphoglycosyltransferase involved in capsule initiation. The first, at KL102 position 8,689, reduced an eight-adenine tract to seven (A8→A7) and occurred in two genomes. The second, at position 8,787, reduced a seven-adenine tract to six (A7→A6) and occurred in eight genomes. Both contractions were predicted to cause frameshift mutations.

Analysis of original sequencing reads confirmed the assembly-derived contractions in four representative genomes (29–71 supporting fragments per genome), with no fragments supporting the reference alleles. Conversely, four control genomes yielded 264 fragments supporting the reference alleles and none supporting the contractions. Shorter flanking sequences produced identical results (Supplementary Table S4).

Additional short indels affected several KL102 genes, including *wbaP*, *wzc* and *gtr306*. These included one- and two-nucleotide deletions in *wbaP* at KL102 positions 9,107 and 9,392, respectively, each detected in two genomes and predicted to cause frameshifts. Seven of the eight genomes carrying the *wbaP* A7→A6 contraction also carried a single-nucleotide deletion at position 15,228 in *gtr306*. The independent contribution of the *gtr306* deletion to predicted capsule-null status could not be established. A non-coding insertion at position 2,215 occurred in four genomes, only one of which was predicted to be capsule-null.

#### 7.2.3 Stop-codon-generating substitutions affect initiation, assembly and surface-associated genes

Targeted analysis identified 16 distinct nonsense substitutions: 13 in *wbaP*, two in *wzc* and one in *gtr306*, affecting genes involved in capsule initiation, export and repeat-unit assembly, respectively. These accounted for 21 mutation occurrences across 18 genomes, all predicted to be capsule-null. Most substitutions occurred in individual genomes, although the *wbaP* substitution at position 9,291 (C→A) was detected in two genomes.

Nonsense substitutions in *wbaP* and *wzc* occurred in 14 and four genomes, respectively. Three genomes carried both a *wzc* substitution at position 6,482 (G→T) and a *gtr306* substitution at position 15,236 (G→T), preventing the independent contribution of the latter to predicted capsule-null status from being established.

Broader screening of KL102 coding sequences identified 28 additional nonsense substitutions, comprising 35 mutation occurrences across 33 genomes. These affected *wzi* (four substitutions), *wzy* (two), *wzx* (three), the predicted glycosyltransferase genes *gtr303* (six), *gtr304* (five) and *gtr306* (six), and *ghl73* (two). Of the 33 carrier genomes, 32 were not predicted to be capsule-null.

Four distinct *wzi* nonsense substitutions occurred across eight genomes, seven of which were not predicted to be capsule-null. Despite Kaptive reporting protein truncations, none of the five genomes carrying nonsense substitutions in *wzy* or *wzx* was predicted to be capsule-null.

#### 7.2.4 Nucleotide composition and repetitive-sequence context of KL102 lesions

Analysis of the 17 annotated KL102 coding sequences (19,116 bp) identified 159 homopolymer tracts of at least five consecutive identical nucleotides (8.32 tracts/kb). Densities ranged from 0.86 tracts/kb in *ugd1* to 15.41 in *wzx*. Among three frequently affected genes, *gtr306* had lower GC content (27.0%) and a higher density of homopolymers ≥7 nucleotides (4.25 tracts/kb) than *wbaP* (32.7%; 2.82 tracts/kb) or *wzc* (34.3%; 0.93 tracts/kb).

Of the 25 small deletion signatures examined, 13 (52.0%) overlapped homopolymers of at least five nucleotides, increasing to 14 (56.0%) when deletions within five nucleotides of these tracts were included. The within-gene random-placement model predicted approximately 8.59 deletions meeting this proximity criterion, corresponding to 1.63-fold enrichment (Monte Carlo upper-tail *P* = 0.014).

This enrichment was particularly pronounced in *gtr306*, where five of seven deletions (71.4%) occurred within five nucleotides of qualifying homopolymers, representing 2.56-fold enrichment. Excluding *gtr306* reduced the enrichment to 1.36-fold, with nine of 18 deletions (50.0%) meeting the proximity criterion. This enrichment was no longer statistically significant (*P* = 0.151).

Homopolymer density did not consistently correspond to the frequency of recorded alterations. Despite having the highest homopolymer density, *wzx* accounted for only eight gene-associated alteration occurrences after exclusion of the predominant 661-bp deletion, compared with 44 in *wbaP* and 39 in *gtr306*.

#### 7.2.5 Gene- and function-specific distribution of KL102 lesions

After excluding the predominant 661-bp deletion, *wbaP*, which encodes the initiating phosphoglycosyltransferase, remained the most frequently affected gene, with 44 gene-associated alteration occurrences representing 32 distinct alterations. The predicted glycosyltransferase gene *gtr306*, involved in repeat-unit assembly, followed closely with 39 occurrences representing 18 distinct alterations.

The distribution of alterations differed between predicted capsule-status groups. Among the 45 predicted capsule-null genomes lacking the 661-bp deletion, *wbaP* accounted for 38 gene-associated occurrences, followed by *gtr306* (10) and *wzc* (8). In contrast, among the 1,282 KL102 genomes not predicted to be capsule-null, *gtr306* accounted for 29 occurrences, compared with six in *wbaP* and one in *wzc*. Across both groups, excluding all structural deletions yielded comparable numbers of smaller alterations in *gtr306* (39 occurrences) and *wbaP* (37).

All ten *gtr306*-associated alteration occurrences among predicted capsule-null genomes lacking the 661-bp deletion occurred alongside lesions in either *wbaP* (seven genomes) or *wzc* (three genomes). The positional, gene-specific and functional distributions of KL102 alterations according to predicted capsule status are summarised in Fig. 2a–c.

**Figure 2.**
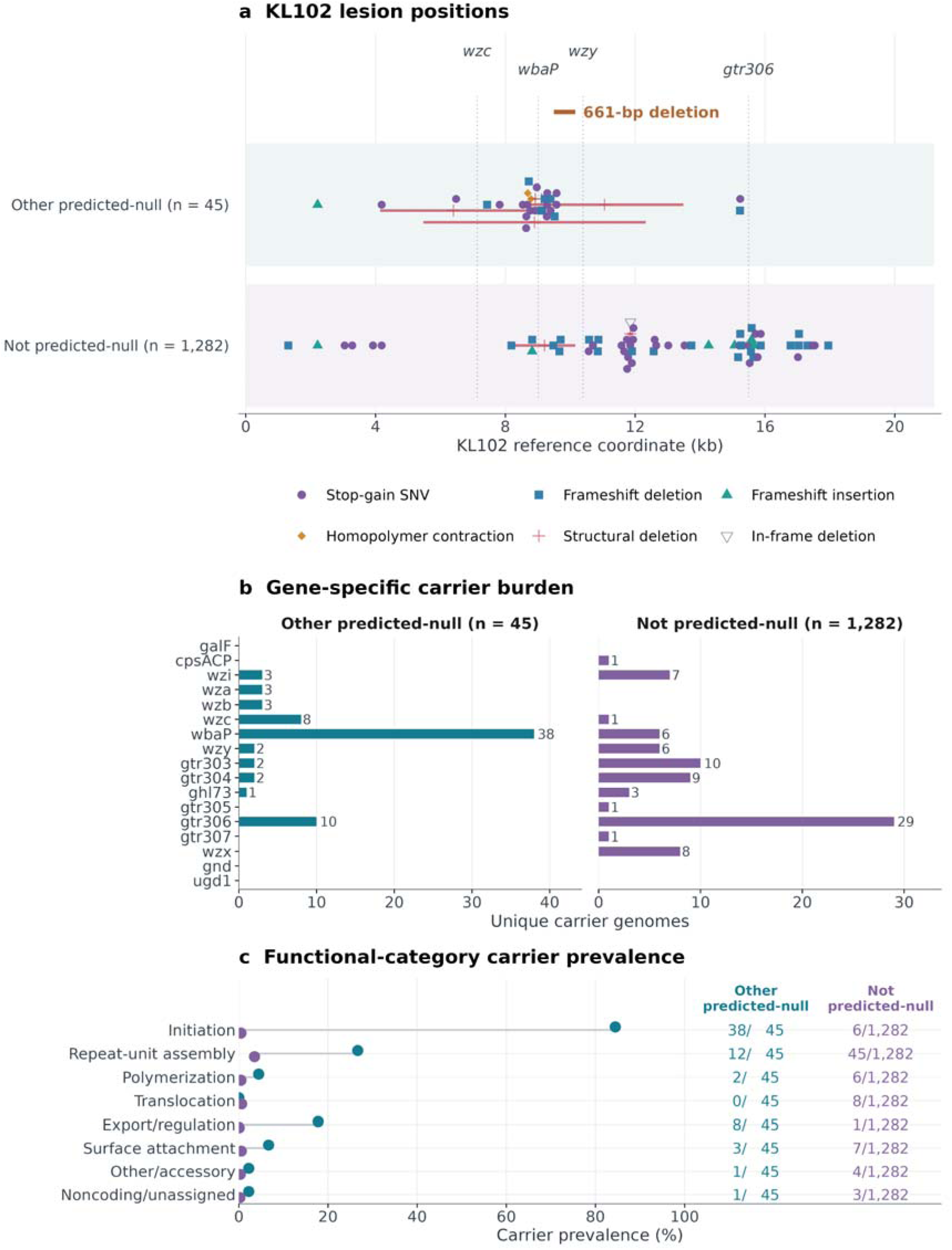
Positional distribution and functional burden of KL102 lesions in *Klebsiella pneumoniae* ST307. Comparisons distinguish predicted capsule-null genomes lacking the predominant 661-bp deletion (n = 45) from genomes not predicted to be capsule-null (n = 1,282). **(a)** Positional distribution of lesions across the 21,217-bp KL102 reference locus according to Kaptive-predicted capsule status. Symbols distinguish stop-gain single-nucleotide variants (SNVs), frameshift deletions, frameshift insertions, homopolymer contractions, structural deletions and in-frame deletions. Horizontal red lines indicate structural-deletion intervals, while dotted vertical lines mark selected gene positions. The orange annotation identifies the 661-bp *wbaP–wzy* deletion carried by 176 Zambian genomes, shown separately from the comparison groups. **(b)** Gene-specific distribution of lesion carriers. Horizontal bars indicate the number of unique genomes carrying at least one lesion affecting each annotated KL102 gene. **(c)** Prevalence of lesion carriers across functional categories: capsule initiation, repeat-unit assembly, polymerisation, translocation, export/regulation, surface attachment, accessory functions and non-coding or unassigned regions. Coloured points indicate the percentage of affected genomes within each capsule-status group, with corresponding carrier counts and denominators (n/N) shown alongside. Functional categories were assigned according to the affected genes or genomic regions. In panels (b) and (c), genomes were counted once per affected gene or functional category but could contribute to multiple genes or categories.

### 7.3 Phylogenetic origins, recurrence and inheritance of KL102 lesions

#### 7.3.1 The 661-bp deletion is associated with a strongly supported lineage, but its ancestral origin remains unresolved

All 176 genomes carrying the 661-bp *wbaP–wzy* deletion originated from the Zambian neonatal cohort and formed a single phylogenetic group in both recombination-masked and matched-position unmasked reconstructions. The defining branch received SH-aLRT and ultrafast bootstrap support of 100/100, with a site-concordance factor of 100% across 35 decisive nucleotide sites. The position of this lineage relative to other KL102 lesion carriers is shown in Fig. 3a, while the complete midpoint-rooted phylogeny of all 1,505 ST307 genomes is presented in Supplementary Fig. S1.

**Fig. 3.**
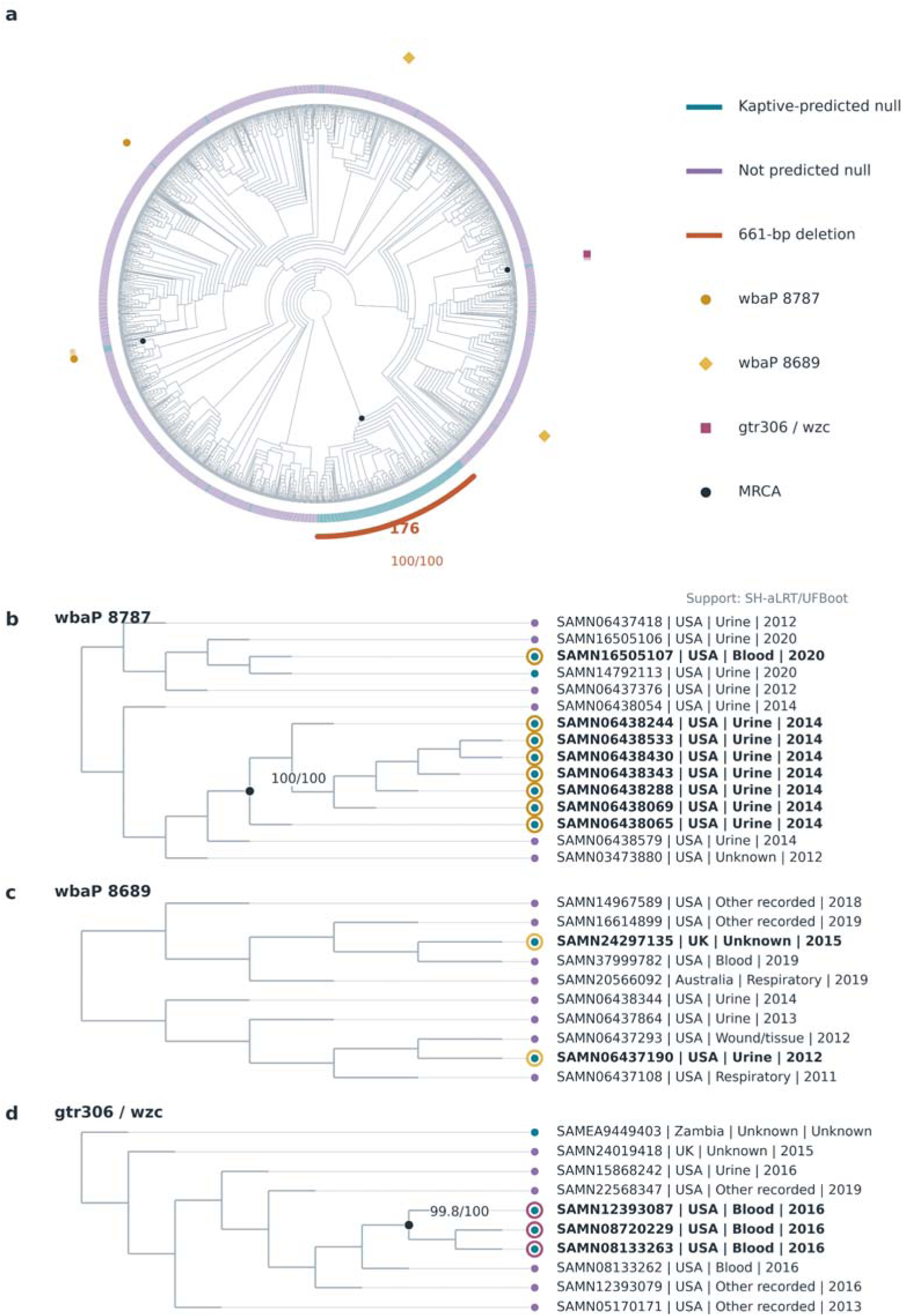
Phylogenetic distribution and evolutionary relationships of selected KL102 lesions in *Klebsiella pneumoniae* ST307. **(a)** Circular representation of the midpoint-rooted, recombination-masked maximum-likelihood phylogeny of 1,503 KL102 genomes, derived from the supported 1,505-genome phylogeny after excluding two genomes assigned to alternative K loci. The inner annotation ring indicates Kaptive-predicted capsule-null (teal) and not-predicted capsule-null (purple) classifications. The orange arc highlights the 176-genome lineage carrying the 661-bp *wbaP–wzy* deletion. Symbols identify carriers of the *wbaP* homopolymer contractions at KL102 reference positions 8787 (A7→A6) and 8689 (A8→A7), and genomes sharing the *gtr306* and *wzc* nonsense substitutions. **(b)** Focused subtree of the eight *wbaP* 8787 contraction carriers, comprising a seven-genome monophyletic group and one separately positioned carrier. **(c)** Focused subtree of the two *wbaP* 8689 contraction carriers in distinct phylogenetic backgrounds. **(d)** Focused subtree of the three genomes carrying both *gtr306* and *wzc* nonsense substitutions. In panels (b–d), coloured outlines identify focal allele carriers, filled tip symbols indicate predicted capsule status, and black circles mark the most recent common ancestors (MRCAs) of highlighted carrier groups. Selected noncarriers provide phylogenetic context. Tip labels indicate genome accession, country, specimen category and collection year, separated by vertical bars. “Other recorded” denotes specimens with recorded sources outside the predefined categories, while “Unknown” indicates missing or insufficiently informative specimen-source metadata. Branch support values (SH-aLRT/UFBoot) were obtained from the original supported phylogeny. All panels retain the original midpoint rooting and are displayed as cladograms, with branch lengths not proportional to genetic distances.

Ancestral-state reconstruction did not identify a unique branch on which the deletion was acquired because reference genotypes could not be reliably assigned to relevant noncarriers in the archival deletion matrix. Alternative rooting approaches also yielded different root placements (Supplementary Figs S2 and S3), indicating that the direction of reconstructed evolutionary transitions remains conditional on midpoint rooting.

The 1,900-bp deletion in SAMEA6375495 encompassed the entire 661-bp region and shared its downstream boundary but differed in its upstream boundary and junction sequence. Its carrier belonged to a separate three-genome phylogenetic group (SH-aLRT/ultrafast bootstrap = 91.1/100), whose other two genomes retained all 17 annotated KL102 genes. No direct ancestral relationship between the two deletion variants was identified. A separate 4,520-bp deletion occurred in two related genomes outside the Zambian deletion-associated lineage.

#### 7.3.2 The two *wbaP* homopolymer contractions exhibit different patterns of recurrence and inheritance

The A8→A7 contraction at position 8,689 occurred in two phylogenetically separated genomes from the USA (urine, 2012) and the United Kingdom (specimen source unknown, 2015) (Fig. 3c). Their most recent common ancestor (MRCA), with 1,060 sampled descendants, was inferred to retain the reference allele. Separate acquisitions were inferred in both recombination-masked and matched-position unmasked phylogenies.

The eight carriers of the A7→A6 contraction at position 8,787 belonged to a broader ancestral group of 259 American genomes whose common ancestor was inferred to retain the reference allele (Fig. 3b). Seven carriers formed a closely related group of urine isolates collected in Houston in 2014 (SH-aLRT/ultrafast bootstrap = 100/100; site-concordance factor = 96.55% across 29 decisive sites). The eighth carrier was recovered from blood in the USA in 2020 and occupied a separate phylogenetic position. Ancestral-state reconstruction inferred one acquisition for each carrier group.

All seven Houston isolates also carried a deletion in *gtr306* at position 15,228, for which a single acquisition was inferred on the same ancestral branch as the *wbaP* contraction. The relative order of acquisition of the two alterations could not be resolved.

#### 7.3.3 Other KL102 alterations show different patterns of recurrence and shared inheritance

Other KL102 insertions, deletions and nonsense substitutions exhibited varying patterns of recurrence and inheritance. The *gtr306* deletions at positions 15,170 and 15,588 occurred in five and four inferred phylogenetic groups, respectively, including carriers from different countries. An insertion at position 15,587 in *gtr306* and the non-coding insertion at position 2,215 occurred in two and three inferred acquisition groups, respectively. At least two changes were inferred for each of three nonsense substitutions affecting *gtr303*, *gtr304* and *gtr306*. Conversely, three Swiss urine isolates shared a *wzi* nonsense substitution at position 3,920 within a strongly supported group (99.9/100) (Supplementary Table S5).

Shared nonsense substitutions were also identified among closely related bloodstream isolates. Two American blood isolates collected on 16 March 2014 shared a *wbaP* nonsense substitution at position 9,291. A separate group of three blood isolates collected in New York in 2016 carried nonsense substitutions in *wzc* (position 6,482) and *gtr306* (position 15,236). Their common ancestor was reconstructed as possessing both alterations, with one acquisition inferred for each. Two of these genomes had nucleotide-identical assemblies (Fig. 3d).

#### 7.3.4 Predicted capsule-null genomes more frequently share KL102 alterations within related phylogenetic groups

The 176 genomes carrying the predominant 661-bp *wbaP*–*wzy* deletion were excluded from this comparison to prevent a single, heavily sampled lineage from dominating the analysis.

Among the 42 alteration-positive predicted capsule-null genomes, 33 distinct alterations were identified, nine of which occurred in multiple genomes. Seven of these nine alterations were confined to single inferred phylogenetic groups, whereas two occurred in separate groups.

Overall, 18 of the 42 genomes (42.9%) belonged to six distinct groups of related carriers sharing at least one alteration, comprising one seven-genome group, one three-genome group and four two-genome groups.

Among the 74 alteration-positive genomes not predicted to be capsule-null, 61 distinct alterations were identified. Eleven occurred in multiple genomes, nine of which were distributed across separate inferred phylogenetic groups. Eleven of the 74 genomes (14.9%) belonged to five distinct groups of related carriers, the largest comprising three Swiss urine isolates.

When alterations were considered individually, 35 inferred carrier groups were identified among predicted capsule-null genomes (27 single-carrier and eight multi-carrier groups), compared with 76 among genomes not predicted to be capsule-null (71 single-carrier and five multi-carrier groups). The eight marker-specific multi-carrier groups in the predicted capsule-null population corresponded to six distinct sets of genomes because two sets shared multiple alterations (Supplementary Table S5).

The higher proportion of alteration-positive genomes belonging to multi-carrier groups among predicted capsule-null genomes (42.9% versus 14.9%) remained evident after excluding the largest group from each population (11/35, 31.4% versus 8/71, 11.3%).

The distribution of single- and multi-carrier lesion groups across the KL102 phylogeny, annotated by Kaptive-predicted capsule status, is shown in Fig. 4.

**Figure 4.**
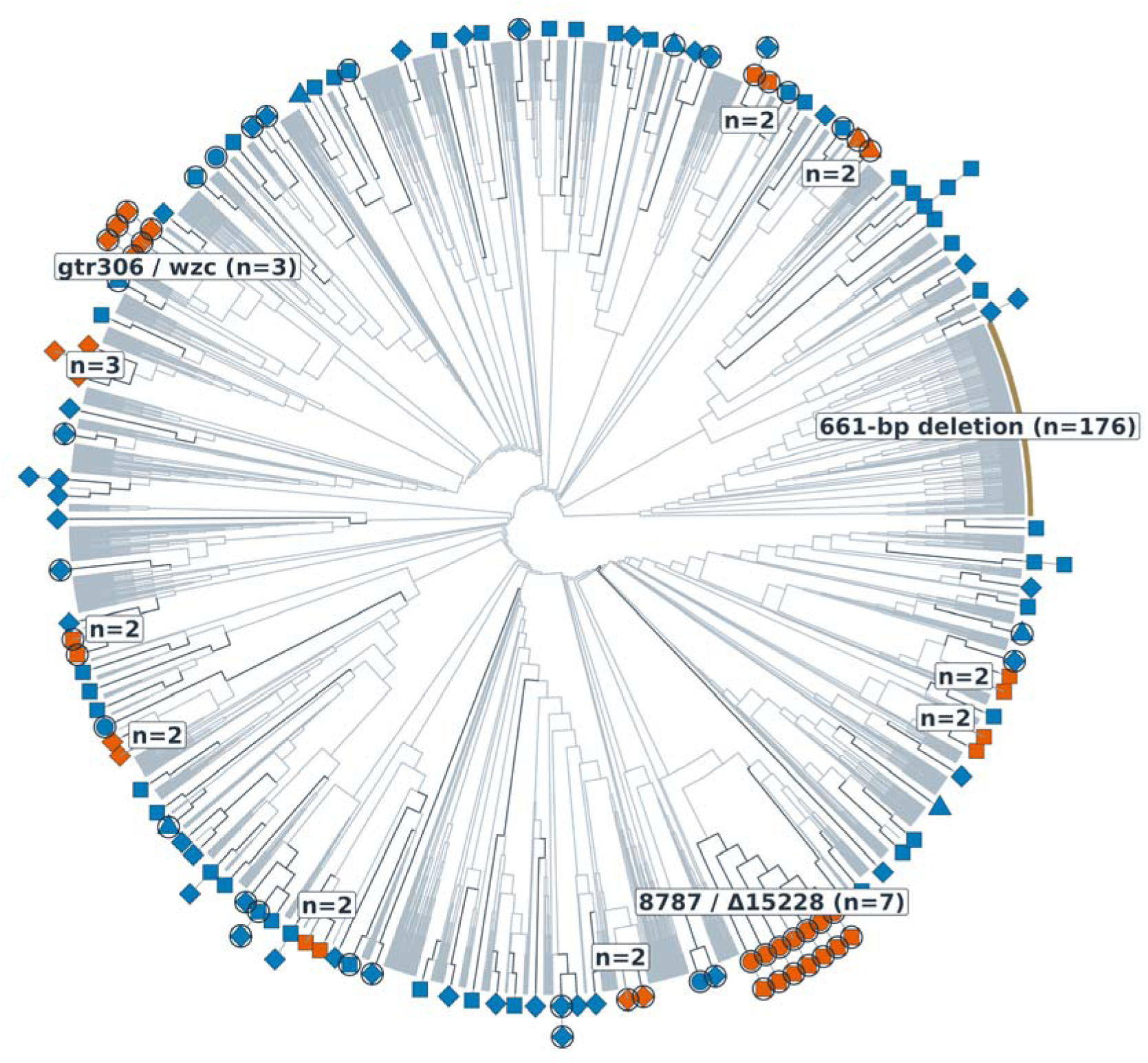
Comparative phylogenetic clustering of KL102-associated lesions by predicted capsule status in *Klebsiella pneumoniae* ST307. Circular representation of the recombination-masked maximum-likelihood phylogeny of 1,503 KL102-associated *K. pneumoniae* ST307 genomes, illustrating the phylogenetic grouping of capsule-locus lesions according to predicted capsule status. The tree was derived from the midpoint-rooted 1,505-genome phylogeny after exclusion of two genomes carrying alternative capsule loci. Lesions were assigned to putative carrier-origin groups using strict phylogeny-based criteria. The dominant 661-bp deletion is displayed separately from the other 137 alternative-allele observations. Symbol shapes distinguish molecular lesion classes: circles 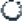 indicate homopolymer-associated insertions or deletions (indels), squares 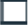 indicate other indels, diamonds 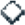 indicate single-nucleotide variants (SNVs), and triangles 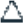 indicate structural deletions. Orange symbols 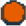 identify lesion observations belonging to multi-carrier groups, defined as inferred carrier-origin groups containing at least two sampled genomes, whereas blue symbols 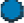 indicate single-carrier occurrences. A black circular outline 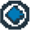 surrounding a symbol identifies a genome classified by Kaptive as predicted capsule-null; the absence of an outer circle 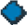 indicates a genome not predicted to be capsule-null. Numerical annotations (*n*) specify the number of sampled genomes carrying the indicated lesion within an inferred carrier-origin group. The label **8787/**Δ**15228 (n=7)** identifies two co-inherited lesions: a single-adenine deletion within an eight-adenine homopolymer tract in *wbaP*, producing the A8→A7 change at KL102 reference position 8689. Δ**15228** denotes a separate 1-bp deletion at position 15228. Both lesions occur in the same seven sampled genomes. The label ***gtr306/wzc* (n=3)** identifies co-inherited nonsense SNVs in *gtr306* (position 15236, G→T) and *wzc* (position 6482, G→T), observed in the same three genomes. The **661-bp deletion (n=176)** annotation identifies the deletion associated with the *wbaP–wzy* region, represented separately from other KL102 lesions. Where lesions share identical carrier sets, their group-size annotations are combined to avoid redundant labeling. Unnamed annotations, such as *n*=2 or *n*=3, similarly indicate the number of sampled carriers in the corresponding inferred lesion group.

### 7.4 Geographical distribution and specimen sources of predicted capsule-null genomes

Of the 45 predicted capsule-null genomes outside Zambia, 35 (77.8%) originated from the USA, nine from six other countries and one had no recorded geographical origin. Urine was the most frequently recorded specimen source (18/45, 40.0%), followed by blood (8/45, 17.8%), respiratory specimens (5/45), gastrointestinal specimens (4/45) and wound/tissue specimens (1/45). Four genomes had other recorded specimen sources and five lacked informative specimen-source metadata.

Specimen-source comparisons were restricted to the 1,314 KL102 genomes outside the Zambian cohort, comprising 45 predicted capsule-null genomes and 1,269 not predicted to be capsule-null. The proportion predicted to be capsule-null within each specimen category was 4.2% (18/433) for urine, 5.3% (8/150) for blood, 4.0% (5/124) for respiratory specimens, 4.6% (4/87) for gastrointestinal specimens and 1.4% (1/69) for wound/tissue specimens. No statistically significant association was detected across the five specimen categories (conditional Monte Carlo test, P ≈ 0.77) or between blood and urine specimens (Fisher’s exact test, P = 0.502) (Supplementary Table S6).

Of the 18 predicted capsule-null genomes belonging to multi-carrier groups, seven were urine-derived and five blood-derived. Among the ten nearest phylogenetic comparators of the seven-genome urine-associated group lacking the focal alterations and not predicted to be capsule-null, seven were also urine-derived. Specimen-source clustering was therefore observed among both lesion carriers and neighbouring noncarriers.

### 7.5 Cp2/Cps2 sequence variation, predicted coding consequences and phylogenetic relationships

#### 7.5.1 Cp2/Cps2 is highly conserved but exhibits CDS12 homopolymer-length variation

Cp2 was detected in all 221 predicted capsule-null genomes. Homopolymer-length variation was identified within CDS12, which encodes a putative UDP-phosphate glucose phosphotransferase associated with polysaccharide biosynthesis. Four configurations were identified, designated G7, G8, G9 and G10 according to the number of consecutive guanines in the homopolymer tract. Among the 1,503 KL102 genomes, G8 predominated (1,341/1,503, 89.2%), followed by G7 (154, 10.2%), G9 (4) and G10 (3); one genome remained unresolved. Both genomes assigned alternative K loci carried G8 (Supplementary Table S7).

The G8 configuration corresponded to a 1,404-nucleotide coding sequence predicted to encode a 467-amino-acid protein. In contrast, G7 contained a 1,403-nucleotide coding sequence with a predicted frameshift and premature termination at amino acid position 94. The less frequent G9 and G10 configurations were likewise predicted to introduce premature termination codons at positions 99 and 95, respectively.

Raw-read validation of the assembly-derived G7 configuration yielded 20 nonredundant sequencing datasets from 24 accession-level alignments. G7 predominated in all 20 datasets, with 624 fragments supporting G7 and one supporting G8, at a mean local sequencing depth of 70.8× (Supplementary Table S7). The predicted coding consequences and their effects on Cp2-associated polysaccharide production were not experimentally assessed.

#### 7.5.2 CDS12 alleles exhibit distinct phylogenetic, geographical and specimen-source distributions

Of the 154 G7 carriers, 148 (96.1%) formed a strongly supported phylogenetic group (SH-aLRT/ultrafast bootstrap = 99.8/100), consistently recovered in recombination-masked and matched-position unmasked reconstructions. Of the remaining six carriers, four formed a separate, strongly supported group (100/100), while two occurred in distinct phylogenetic backgrounds containing G8-bearing genomes. All 176 members of the predominant Zambian KL102 deletion-associated lineage carried G8 and occurred outside the principal G7-associated group (Supplementary Table S7).

Two G9 carriers formed a strongly supported exclusive pair (100/100), and one G9 and one G10 carrier formed a strongly supported mixed-allele pair (100/100). No exclusive G10 group was identified. These relationships were recovered in both recombination-masked and matched-position unmasked phylogenies (Fig. 5).

**Figure 5.**
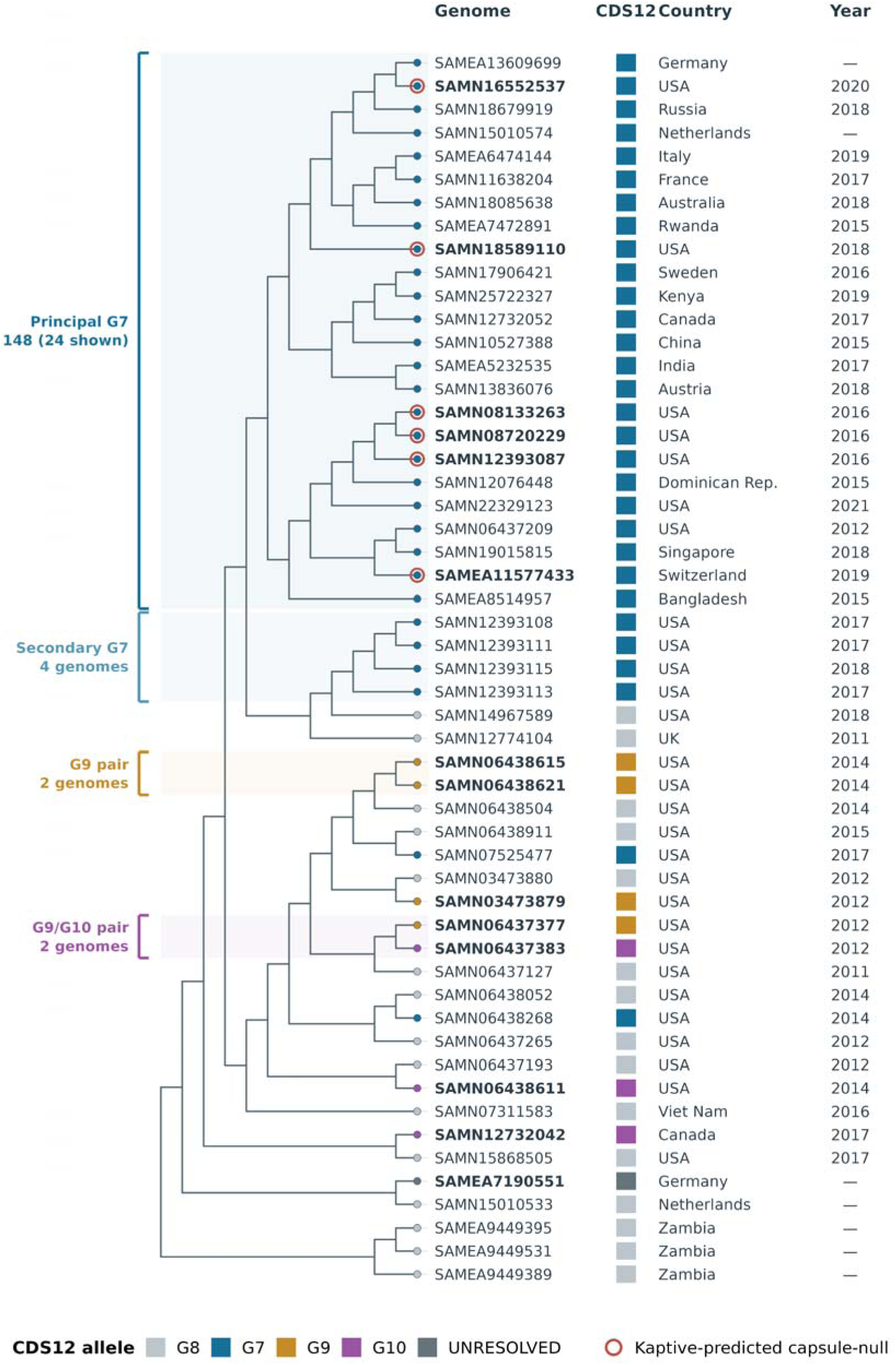
Phylogenetic distribution of CP2 CDS12 homopolymer alleles and associated sampling metadata in *Klebsiella pneumoniae* ST307. The rectangular cladogram comprises 53 genomes selected from the recombination-masked maximum-likelihood phylogeny originally inferred for 1,505 ST307 genomes and subsequently restricted to the 1,503 KL102 genomes. The original relationships between retained genomes were preserved; branch lengths are not proportional to genetic distance or sampling time. The displayed genomes include 24 representatives of the principal 148-genome G7 clade, all six G7 genomes outside this clade, all four G9 and three G10 genomes, one genome with an unresolved allele, and 15 G8 contextual genomes. Principal-G7 representatives were chosen to retain all six Kaptive-predicted capsule-null genomes while sampling collection-year extremes, geographic breadth and phylogenetic diversity; G8 genomes were selected to provide phylogenetic context. Terminal circles and adjacent squares indicate the CDS12 allele: G7, G8, G9 and G10 denote homopolymeric tracts containing seven, eight, nine and ten guanines, respectively. Red-outlined circles identify genomes classified as Kaptive-predicted capsule-null at the KL102 locus; these predictions do not establish the CP2 phenotype. Colored brackets and pale shading mark groups identified on the full phylogeny; their labels report full group sizes rather than solely the genomes shown. For the principal G7 clade, 99.8/100 denotes SH-aLRT and ultrafast bootstrap support, respectively, from the original 1,505-genome support tree. The country and year columns report sampling metadata for displayed genomes; em dashes denote unavailable collection years. Neither geographic origins nor the direction or number of independent repeat-length mutations were reconstructed.

The principal G7-associated group was geographically diverse, with recorded collection years spanning 2012–2021. Recorded specimen sources included urine (n = 20), gastrointestinal (n = 16), blood (n = 15) and respiratory specimens (n = 15); 65 genomes (43.9%) lacked informative specimen-source metadata. All six G7 carriers outside the principal group were American urine isolates collected between 2014 and 2018. G9 and G10 carriers originated from the USA or Canada (Supplementary Table S7).

Within the KL102 population, six of 148 genomes (4.1%) in the principal G7-associated group were predicted to be capsule-null, compared with 215 of 1,355 genomes (15.9%) outside it. After excluding the 176 carriers of the predominant 661-bp KL102 deletion, the corresponding proportions were 4.1% (6/148) and 3.3% (39/1,179), respectively. The number and direction of historical CDS12 homopolymer-length transitions could not be uniquely resolved.

## 8 Discussion

This study advances understanding of capsule disruption in *Klebsiella pneumoniae* ST307 by demonstrating substantial molecular and evolutionary heterogeneity underlying predicted capsule loss within a lineage marked by strong conservation of capsular locus identity. While previous investigations of ST307 have documented disruptions of KL102 involving insertion sequences and, more recently, a large deletion affecting essential capsule biosynthesis genes, the diversity of mechanisms contributing to capsule disruption has remained incompletely characterised.^1,15,16^ The present findings establish that predicted capsule loss in ST307 is associated with a spectrum of structural deletions, short frameshift indels, and nonsense substitutions. Moreover, phylogenetic analyses indicate that these alterations arise through both independent mutational events and shared inheritance, with some variants retained within clinically significant groups of related isolates.

The predominance of the 661-bp *wbaP–wzy* deletion among predicted capsule-null genomes is attributable to the representation of a major Zambian outbreak-associated lineage. Its absence from all genomes outside the Zambian cohort, together with identical deletion boundaries and strongly supported monophyly, supports a shared evolutionary origin followed by clonal expansion. These findings extend the observations of Phillips et al.^16^ by situating the deletion-associated lineage within a broader global phylogenetic context. However, neither the precise acquisition branch nor the geographical origin of the deletion could be established. Uncertainty in ancestral allele reconstruction and alternative root placements precluded unequivocal determination of its evolutionary direction. The identification of a larger, overlapping 1,900-bp deletion in a separate phylogenetic background further demonstrates that disruption of this region can occur through distinct structural events rather than necessarily reflecting progressive modification of a single ancestral deletion.

A notable finding was the absence of detectable IS elements at or within the examined flanks of all eight structural-deletion signatures. This observation contrasts with previously reported KL102 disruptions involving ISKpn7 and ISKpn14, as well as with findings in ST258, where IS-mediated inactivation of *wbaP* is a prominent mechanism of capsule loss.^1,10,15^ Although the absence of detectable IS elements does not exclude their historical involvement, the present findings indicate that structural disruption of KL102 does not require identifiable local IS activity. The short repeat identified at the 1,900-bp deletion junction provides a plausible substrate for repeat-associated deletion, whereas no comparable arrangement was identified for the 661-bp lesion. The molecular mechanism responsible for the latter remains unresolved.

In addition to structural deletions, recurrent homopolymer contractions in *wbaP* provide evidence for another mechanism contributing to predicted capsule loss. Homopolymeric sequences are susceptible to slipped-strand mispairing during DNA replication, which can alter repeat length and disrupt the reading frame of affected genes.^44,45^ The independent occurrence of identical contractions in phylogenetically separated ST307 genomes, supported by original sequencing reads, is consistent with replication slippage at susceptible sequence tracts. Furthermore, the enrichment of short deletions within or near homopolymers suggests that repetitive-sequence architecture contributes to the localisation of mutations within KL102. This relationship was particularly pronounced in *gtr306*, and the enrichment was no longer statistically significant when this gene was excluded. Therefore, the influence of homopolymer architecture appears to vary across the locus rather than representing a uniform determinant of mutational susceptibility. Although repeat-length variation can facilitate reversible changes in bacterial surface structures, whether the identified contractions mediate reversible capsule phase variation in ST307 remains to be established.

The distribution of alterations across capsule biosynthesis genes indicates that mutational susceptibility alone cannot account for the observed patterns of predicted capsule loss. Despite the higher homopolymer density in several other genes, *wbaP* was the principal target of disruptive alterations among predicted capsule-null genomes, even after exclusion of the predominant Zambian deletion. This observation aligns with the species-wide findings of Haudiquet et al.^11^, who reported preferential inactivation of genes involved in the early stages of capsule biosynthesis, particularly *wbaP* and its functional counterpart *wcaJ*. Experimental disruption of these initiating glycosyltransferases has been shown to alter capsule production, virulence, biofilm formation and phage susceptibility.^46,47^ Interruption of polysaccharide synthesis at its initiation may impose fewer physiological costs than disruption of subsequent biosynthetic steps, where accumulation of lipid-linked intermediates and interference with other cell-envelope processes may occur.^11^ The concentration of lesions in *wbaP* may therefore reflect both the availability of mutational substrates and differences in the fitness consequences of disrupting individual biosynthetic functions. Experimental comparisons of the different lesions are necessary to distinguish these effects. The distribution of alterations in *gtr306* offers further insight into the relationship between genetic disruption and predicted capsule phenotype. Although this gene exhibited numerous frameshift and nonsense mutations, its disruption was also common among genomes not predicted to be capsule-null. Additionally, all *gtr306* alterations identified in the additional predicted capsule-null population occurred alongside lesions in *wbaP* or *wzc*. These findings do not establish an independent contribution of *gtr306* disruption to capsule loss but suggest that such alterations may modify polysaccharide composition or structure without necessarily abolishing capsule production. In contrast, the identification of premature termination codons in *wzy* and *wzx* among genomes not predicted to be capsule-null underscores the limitations of interpreting rule-based phenotype predictions as evidence of functional integrity. While Kaptive provides a valuable framework for recognising potentially capsule-deficient genomes, the biological consequences of individual lesions depend on their effects on protein function and the broader biosynthetic pathway.^13^ Distinguishing between capsular locus identity, predicted capsule phenotype, and experimentally demonstrated capsule production is therefore particularly important when assessing the suitability of strains for capsule-targeted interventions.

The evolutionary distribution of KL102 lesions further distinguishes recurrent mutational events from their subsequent retention within bacterial populations. Independent acquisitions of identical *wbaP* homopolymer contractions indicate that predicted capsule loss can arise repeatedly within distinct ST307 backgrounds. However, the inheritance of these contractions and other disruptive alterations within related groups demonstrates that their occurrence is not limited to isolated evolutionary events. Capsule-altering variants can also emerge during adaptation to host-associated and spatially structured environments.^21,48^ Even after exclusion of the predominant Zambian lineage, alteration-positive genomes predicted to be capsule-null were more frequently represented within multi-carrier groups than their counterparts not predicted to be capsule-null. This finding is notable in light of the species-wide analysis of Haudiquet et al.^11^, which suggested limited phylogenetic persistence of capsule-deficient lineages. These observations indicate that, within ST307, at least some disruptive lesions can be retained during diversification of related bacterial populations. However, differences in sampling intensity, epidemiological linkage, and lineage-specific characteristics preclude attributing this pattern directly to a selective advantage conferred by capsule disruption.

The clinical distribution of these variants is particularly relevant to prevailing interpretations of the role of the capsule in *K. pneumoniae* pathogenesis. Urine exposure can also suppress mucoidy and select wzc variants that alter capsule chain length and surface association, illustrating how host environments can reshape capsule phenotypes.^49^ Experimental work by Ernst et al.^10^ demonstrated that disruption of capsule biosynthesis in ST258 can enhance biofilm formation, epithelial cell invasion, and persistence within the urinary tract. Although urine was the most frequently recorded source of predicted capsule-null genomes outside Zambia, the proportion of such genomes did not differ significantly between urine and blood or across the principal specimen categories. Additionally, the clustering of urine-derived genomes within the largest additional capsule-null group was also observed among neighbouring genomes not predicted to be capsule-null. These findings do not support a specific association between predicted capsule loss and urinary tract adaptation in the investigated population.

The recovery of predicted capsule-null variants with distinct disruptive lesions from bloodstream specimens outside the Zambian cohort is particularly significant. Alongside the neonatal outbreak described by Phillips et al.^16^, these findings indicate that disruption of canonical capsule biosynthesis is compatible with bloodstream recovery across diverse ST307 genetic backgrounds. This challenges the assumption that an intact capsule is an absolute requirement for invasive infection. Bain et al.^12^ demonstrated that loss of wcaJ function in an ST258 isolate from recurrent bloodstream infection reduced capsule production and increased serum resistance, while also enhancing complement-mediated opsonophagocytosis. In contrast, Villa et al.^1^ reported reduced serum survival following disruption of the primary capsule locus in ST307. These contrasting results highlight that the effects of capsule disruption depend on the specific lesion and bacterial genetic background. Similar genotype-dependent heterogeneity has been reported across clinical and within-host capsule-loss variants.^1^9,2^1^ While the present study cannot determine whether the identified alterations enhance bloodstream fitness, their presence in bloodstream-derived genomes supports a more nuanced understanding of the relationship between capsule production and invasive disease.

The retention of the second putative polysaccharide biosynthesis locus, Cp2, suggests that alternative surface polysaccharides may contribute to the survival of ST307 variants with disrupted KL102. Previous studies have reported conservation of Cp2 within ST307.^1,2^ However, the present findings indicate that conservation of the locus does not necessarily equate to conservation of its coding integrity. Specifically, homopolymer-length variation in CDS12, which encodes a putative phosphotransferase, was associated with substantial predicted protein truncation. The broad geographical distribution of the principal G7-associated group suggests that preservation of the full-length CDS12 coding sequence is not required for ST307 dissemination. The presence of truncated configurations in additional phylogenetic backgrounds further demonstrates that variation within Cp2 is not confined to a single lineage.

Although all carriers of the predominant KL102 deletion retained the full-length G8 configuration, the observed association between CDS12 configuration and predicted capsule-null status was largely absent after these genomes were excluded. Therefore, the population-level data do not provide strong evidence for a general relationship between CDS12 integrity and KL102 disruption. Additionally, the impaired serum survival observed after disruption of the primary capsule locus in an ST307 isolate retaining Cp2 indicates that Cp2 cannot necessarily compensate for loss of the primary capsule.^1^ The functional significance of CDS12 variation, the identity of any polysaccharide produced by Cp2, and its potential contribution to host-associated fitness require direct experimental investigation.

These findings have important implications for interventions targeting capsular polysaccharides. Experimental studies have shown that capsule inactivation or modification can alter susceptibility to capsule-dependent bacteriophages.50 This relationship is supported by experimental studies of phage-selected and naturally variable capsule-deficient mutants.20,47,51,52 Comparative phage genomics further indicates that capsule depolymerases are major determinants of Klebsiella phage host tropism.53 The naturally occurring diversity of KL102 lesions identified in this study suggests that strains assigned the same capsular locus may differ in their susceptibility to such interventions. The extensive diversity of K antigens among invasive isolates also complicates the achievable coverage of capsule-based vaccines.54 Including assessments of biosynthetic gene integrity alongside conventional capsule typing may improve the selection of strains for phage host-range studies and the evaluation of capsule-targeted vaccines.

This study was limited by reliance on publicly available genome assemblies, uneven geographical and clinical sampling, and the absence of experimentally determined capsule phenotypes. While targeted raw-read validation increased confidence in selected homopolymer-associated alterations, comparable validation was not performed for every lesion. Reconstruction of independent mutational events was also dependent on phylogenetic resolution, ancestral-state assumptions, and available genomic sampling. Therefore, the identified carrier groups should be considered putative evolutionary origins rather than definitive counts of historical mutational events.

In conclusion, conserved KL102 locus identity in ST307 can conceal diverse disruptions of capsule-biosynthesis genes that arise independently or persist within lineages, supporting gene-integrity assessment alongside locus typing when evaluating capsule biology and targeted interventions.

## 9 Author statements

### 9.2 Author contributions

Frank Chilombolwa Nyondo: Conceptualisation, Methodology, Software, Data curation, Visualisation, Writing – original draft. Annisa Wening Maharani Putri: Writing – original draft, Writing – review & editing, Validation. Ewurabena S. Ampong: Writing – original draft, Writing – review & editing. Nik Zahirah: Writing – original draft, Writing – review & editing. Sody Munsaka: Supervision, Validation, Writing – review & editing.

### 9.5 Ethical approval

This study involved secondary analysis of publicly available bacterial genome assemblies, sequencing reads and associated non-identifiable metadata. No human participants were recruited, no biological specimens were collected, and no identifiable private information was accessed. Institutional ethical approval was therefore not required.

### 9.6 Consent for publication

Not applicable. This article presents a secondary analysis of de-identified genomic data obtained from public repositories. It does not include any direct or indirect personal identifiers that could reasonably be used to identify any individual.

### 10.6 Declaration on AI usage

GPT-5.6 Sol (OpenAI) was used to assist with drafting, refining and troubleshooting analytical code; interrogating and summarising bioinformatics outputs; preparing figure scripts; organising the manuscript; and streamlining the writing to meet the intended word limit. The model did not generate data, conduct analyses independently or make scientific decisions, and it is not an author. The authors designed the study, selected and curated the data, executed and verified all analyses, interpreted the results, prepared and reviewed the figures and tables, critically revised the manuscript and approved the final content. The authors take full responsibility for the accuracy, originality and integrity of the work.

## 9.7 Acknowledgements

Not Applicable

## 11. Supplementary Figures

**Supplementary Figure S1.**
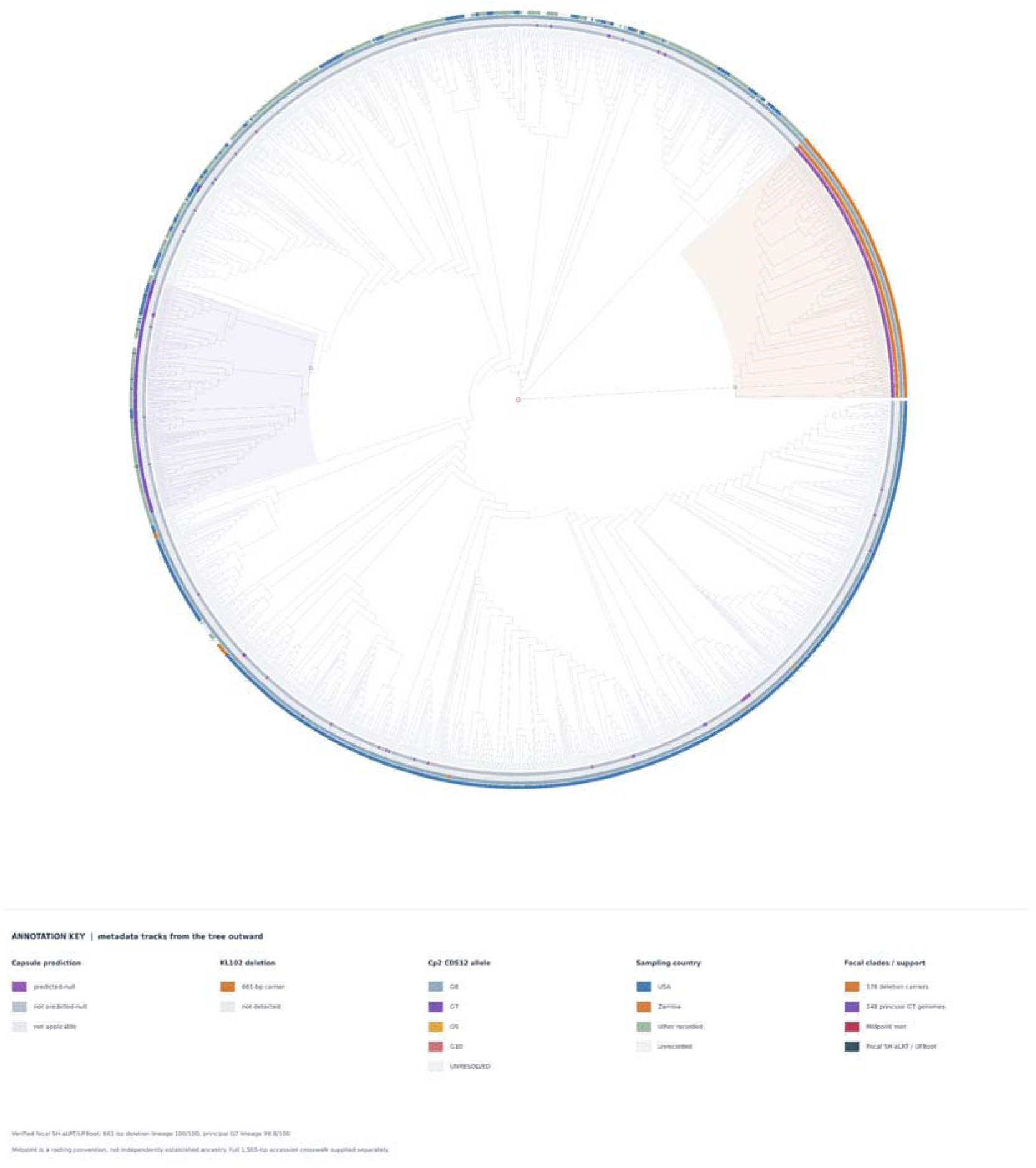
Midpoint-rooted maximum-likelihood phylogeny of the global *Klebsiella pneumoniae* ST307 collection. Circular maximum-likelihood phylogeny comprising 1,505 *Klebsiella pneumoniae* sequence type 307 (ST307) genomes, reconstructed using IQ-TREE 2 under the generalised time-reversible model with correction for single-nucleotide polymorphism (SNP) ascertainment bias (GTR+ASC). The phylogeny was inferred from 31,703 polymorphic positions in the recombination-masked core-genome alignment, following exclusion of the KL102 capsular locus and its 5-kb flanking regions. The original unrooted phylogeny was midpoint-rooted for visualisation and conditional ancestral-state reconstruction. The orange-shaded sector identifies the 176-genome Zambian lineage carrying the 661-bp *wbaP–wzy* deletion, while the purple-shaded sector identifies the principal 148-genome group carrying the G7 homopolymer configuration within Cp2/CPS2 CDS12. The corresponding phylogenetic partitions received SH-like approximate likelihood ratio test (SH-aLRT)/ultrafast bootstrap (UFBoot) support of 100/100 and 99.8/100, respectively. Open circular markers identify these supported partitions, and the red-outlined marker at the centre denotes the adopted midpoint root. Four concentric annotation tracks display, from the tree outwards: (i) Kaptive-predicted capsule status; (ii) presence or absence of the 661-bp KL102 deletion; (iii) Cp2/CPS2 CDS12 homopolymer configuration (G7, G8, G9, G10 or unresolved); and (iv) recorded sampling country, distinguishing Zambia, the USA, other recorded countries and unrecorded geographical origins. Colours and annotation categories are defined in the integrated key. The tree is displayed as a cladogram, with branch lengths not proportional to nucleotide substitutions. Individual accession labels are omitted for legibility; the complete accession-to-tip correspondence and associated metadata are provided in the supplementary data. The midpoint falls on the branch separating the 176 deletion carriers from the remaining 1,329 genomes. This rooting convention does not independently establish the ancestral position of ST307 or the branch on which the deletion first arose.

**Supplementary Figure S2.**
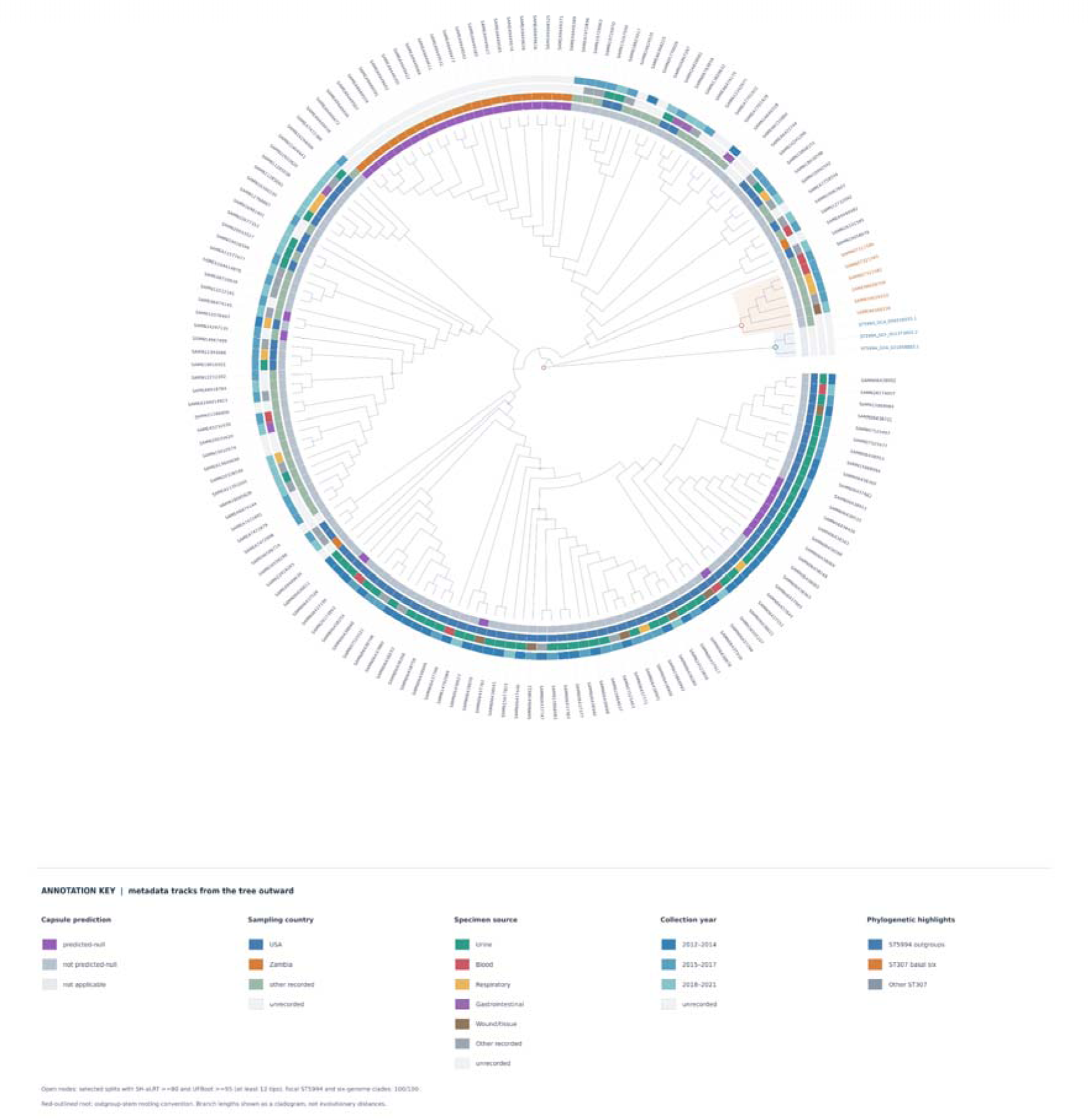
Outgroup-assisted root placement in a phylogeny of *Klebsiella pneumoniae* ST307. Circular maximum-likelihood phylogeny comprising 163 selected *Klebsiella pneumoniae* ST307 genomes and three ST5994/KL13 outgroup genomes. The phylogeny was reconstructed from the reference-aligned, recombination-masked genomic dataset and rooted on the branch leading to the ST5994 outgroup. All 166 genomes are retained, with their accession identifiers displayed around the circumference. The three ST5994 genomes form a distinct monophyletic group, highlighted in blue. Outgroup-assisted rooting separates the ST307 ingroup into a six-genome partition, highlighted in orange, and the remaining 157 genomes. Both the ST5994 outgroup partition and the six-genome ST307 partition received SH-aLRT/UFBoot support of 100/100. Open circular markers indicate selected internal branches with SH-aLRT ≥80, UFBoot ≥95 and at least 12 descendant genomes. The two focal partitions are additionally indicated by prominent outlined markers, while the red-outlined central marker identifies the outgroup-defined root. Four concentric annotation tracks display, from the tree outwards: (i) Kaptive-predicted capsule status; (ii) sampling country; (iii) specimen-source category; and (iv) collection-year interval. Capsule classifications not applicable to the outgroup genomes, as well as unrecorded sampling metadata, are distinguished in the integrated colour key. Recorded collection years are grouped into 2012–2014, 2015–2017 and 2018–2021. The phylogeny is displayed as a circular cladogram with unscaled branch lengths; original maximum-likelihood branch lengths and complete internal-node support values are retained in the accompanying phylogenetic files. SH-aLRT and UFBoot values quantify support for the corresponding phylogenetic partitions and should not be interpreted as independent statistical support for the biological position of the root. The inferred root placement is conditional on the selection and suitability of the ST5994 outgroup genomes.

**Supplementary Figure S3.**
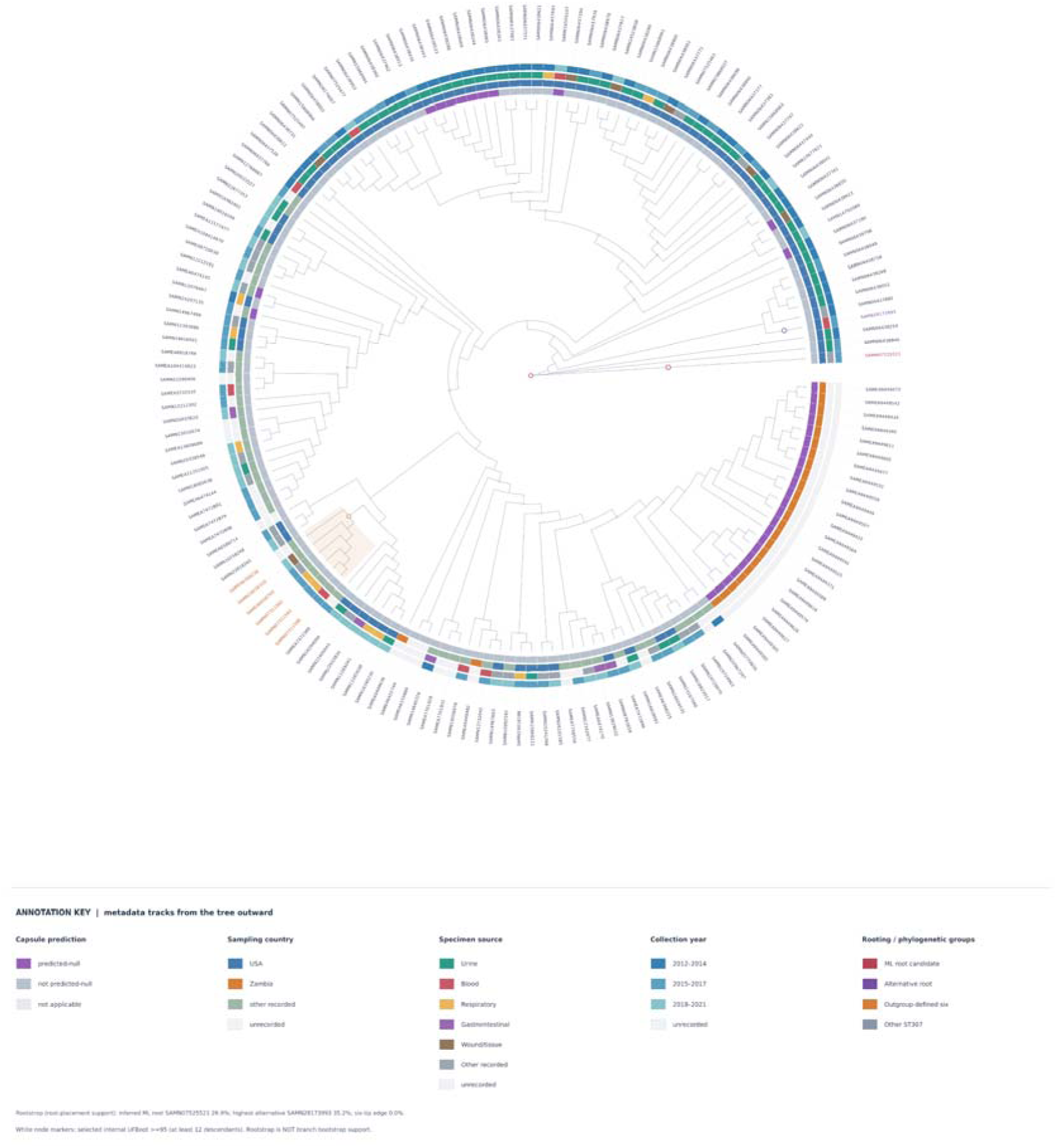
Nonreversible-model root placement and rootstrap support in *Klebsiella pneumoniae* ST307. Circular maximum-likelihood phylogeny comprising the same 163 *Klebsiella pneumoniae* ST307 genomes used as the ingroup in Supplementary Figure S2. Phylogenetic inference was performed using IQ-TREE 2 under a nonreversible nucleotide substitution model (UNREST+FO+G4), allowing root placement to be estimated without an external outgroup. All 163 genomes are retained, with accession identifiers displayed around the circumference. The inferred maximum-likelihood root lies on the branch leading to SAMN07525521, marked in red, and received rootstrap support of 26.9%. The highest rootstrap support, 35.2%, was associated with an alternative root placement on the branch leading to SAMN28173993, marked in purple. The six-genome ST307 partition associated with the outgroup-defined root in Supplementary Figure S2 is highlighted in orange; the corresponding root edge received rootstrap support of 0.0%. The red-outlined central marker identifies the root of the displayed nonreversible-model topology, while the coloured branch markers identify the alternative root placements under comparison. Four concentric annotation tracks display, from the tree outwards: (i) Kaptive-predicted capsule status; (ii) sampling country; (iii) specimen-source category; and (iv) collection-year interval. Annotation categories, including unrecorded metadata, follow the same colour conventions as Supplementary Figure S2. Open circular markers on selected internal branches indicate UFBoot support ≥95 for partitions containing at least 12 descendant genomes. Rootstrap measures support for alternative root placements across bootstrap replicates and is distinct from UFBoot support for internal phylogenetic branches. The tree is displayed as a circular cladogram with unscaled branch lengths; original branch lengths, internal-node support values and rootstrap annotations are retained in the accompanying phylogenetic files. The nonreversible-model root differs from the ST5994-assisted root placement shown in Supplementary Figure S2, and no evaluated root placement received strong rootstrap support. Accordingly, the inferred ancestral orientation of the sampled ST307 phylogeny remains uncertain.

## References

1. Villa L, Feudi C, Fortini D, Brisse S, Passet V, Bonura C, et al. Diversity, virulence and antimicrobial resistance of the KPC-producing Klebsiella pneumoniae ST307 clone. Microb Genom. 2017;3(4):e000110. doi:10.1099/mgen.0.000110.

2. Wyres KL, Hawkey J, Hetland MAK, Fostervold A, Wick RR, Judd LM, et al. Emergence and rapid global dissemination of CTX-M-15-associated Klebsiella pneumoniae strain ST307. J Antimicrob Chemother. 2019;74(3):577–581. doi:10.1093/jac/dky492.

3. Long SW, Olsen RJ, Eagar TN, Beres SB, Zhao P, Davis JJ, et al. Population genomic analysis of 1,777 extended-spectrum beta-lactamase-producing Klebsiella pneumoniae isolates, Houston, Texas: unexpected abundance of clonal group 307. mBio. 2017;8(3):e00489–17. doi:10.1128/mBio.00489-17.

4. Peirano G, Chen L, Kreiswirth BN, Pitout JDD. Emerging antimicrobial-resistant high-risk Klebsiella pneumoniae clones ST307 and ST147. Antimicrob Agents Chemother. 2020;64(10):e01148–20. doi:10.1128/AAC.01148-20.

5. Paczosa MK, Mecsas J. Klebsiella pneumoniae: going on the offense with a strong defense. Microbiol Mol Biol Rev. 2016;80(3):629–661. doi:10.1128/MMBR.00078-15.

6. Struve C, Krogfelt KA. Role of capsule in Klebsiella pneumoniae virulence: lack of correlation between in vitro and in vivo studies. FEMS Microbiol Lett. 2003;218(1):149–154. doi:10.1111/j.1574-6968.2003.tb11511.x.

7. Rendueles O. Deciphering the role of the capsule of Klebsiella pneumoniae during pathogenesis: a cautionary tale. Mol Microbiol. 2020;113(5):883–888. doi:10.1111/mmi.14474.

8. Wyres KL, Wick RR, Gorrie C, Jenney A, Follador R, Thomson NR, et al. Identification of Klebsiella capsule synthesis loci from whole genome data. Microb Genom. 2016;2(12):e000102. doi:10.1099/mgen.0.000102.

9. Tan YH, Chen Y, Chu WHW, Sham LT, Gan YH. Cell envelope defects of different capsule-null mutants in K1 hypervirulent Klebsiella pneumoniae can affect bacterial pathogenesis. Mol Microbiol. 2020;113(5):889–905. doi:10.1111/mmi.14447.

10. Ernst CM, Braxton JR, Rodriguez-Osorio CA, Zagieboylo AP, Li L, Pironti A, et al. Adaptive evolution of virulence and persistence in carbapenem-resistant Klebsiella pneumoniae. Nat Med. 2020;26(5):705–711. doi:10.1038/s41591-020-0825-4.

11. Haudiquet M, Buffet A, Rendueles O, Rocha EPC. Interplay between the cell envelope and mobile genetic elements shapes gene flow in populations of the nosocomial pathogen Klebsiella pneumoniae. PLoS Biol. 2021;19(7):e3001276. doi:10.1371/journal.pbio.3001276.

12. Bain W, Ahn B, Peñaloza HF, McElheny CL, Tolman N, van der Geest R, et al. In vivo evolution of a Klebsiella pneumoniae capsule defect with wcaJ mutation promotes complement-mediated opsonophagocytosis during recurrent infection. J Infect Dis. 2024;230(1):209–220. doi:10.1093/infdis/jiae003.

13. Stanton TD, Hetland MAK, Löhr IH, Holt KE, Wyres KL. Fast and accurate in silico antigen typing with Kaptive 3. Microb Genom. 2025;11(6):001428. doi:10.1099/mgen.0.001428.

14. Wyres KL, Gorrie C, Edwards DJ, Wertheim HFL, Hsu LY, Van Kinh N, et al. Extensive capsule locus variation and large-scale genomic recombination within the Klebsiella pneumoniae clonal group 258. Genome Biol Evol. 2015;7(5):1267–1279. doi:10.1093/gbe/evv062.

15. Arena F, Di Pilato V, Vannetti F, Fabbri L, Antonelli A, Coppi M, et al. Population structure of KPC carbapenemase-producing Klebsiella pneumoniae in a long-term acute-care rehabilitation facility: identification of a new lineage of clonal group 101 associated with local hyperendemicity. Microb Genom. 2020;6(1):e000308. doi:10.1099/mgen.0.000308.

16. Phillips LT, Bates M, Coffin SE, Foster-Nyarko E, Kapasa M, Machona S, et al. Transmission dynamics of Klebsiella pneumoniae in a neonatal intensive care unit in Zambia before and after an infection control bundle. PLoS Glob Public Health. 2026;6(2):e0005965. doi:10.1371/journal.pgph.0005965.

17. Pan YJ, Lin TL, Chen CT, Chen YY, Hsieh PF, Hsu CR, et al. Genetic analysis of capsular polysaccharide synthesis gene clusters in 79 capsular types of Klebsiella spp. Sci Rep. 2015;5:15573. doi:10.1038/srep15573.

18. Nyondo FC. High-risk extended-spectrum β-lactamase-producing Klebsiella pneumoniae ST307 in a neonatal sepsis outbreak in Zambia: a secondary genomic analysis. Access Microbiol. 2026;8(10):001164.v4. doi:10.1099/acmi.0.001164.v4.

19. Chiarelli A, Cabanel N, Rosinski-Chupin I, Zongo PD, Naas T, Bonnin RA, et al. Diversity of mucoid to non-mucoid switch among carbapenemase-producing Klebsiella pneumoniae. BMC Microbiol. 2020;20(1):325. doi:10.1186/s12866-020-02007-y.

20. Hesse S, Rajaure M, Wall E, Johnson J, Bliskovsky V, Gottesman S, et al. Phage resistance in multidrug-resistant Klebsiella pneumoniae ST258 evolves via diverse mutations that culminate in impaired adsorption. mBio. 2020;11(1):e02530–19. doi:10.1128/mBio.02530-19.

21. Unverdorben LV, Pirani A, Gontjes K, Moricz B, Holmes CL, Snitkin ES, et al. Klebsiella pneumoniae evolution in the gut leads to spontaneous capsule loss and decreased virulence potential. mBio. 2025;16(5):e02362–24. doi:10.1128/mBio.0236224.

22. Jolley KA, Maiden MCJ. BIGSdb: scalable analysis of bacterial genome variation at the population level. BMC Bioinformatics. 2010;11:595. doi:10.1186/1471-2105-11-595.

23. Li H. Minimap2: pairwise alignment for nucleotide sequences. Bioinformatics. 2018;34(18):3094–3100. doi:10.1093/bioinformatics/bty191.

24. Xie Z, Tang H. ISEScan: automated identification of insertion sequence elements in prokaryotic genomes. Bioinformatics. 2017;33(21):3340–3347. doi:10.1093/bioinformatics/btx433.

25. Li H. Aligning sequence reads, clone sequences and assembly contigs with BWA-MEM. arXiv [Preprint]. 2013. doi:10.48550/arXiv.1303.3997.

26. Danecek P, Bonfield JK, Liddle J, Marshall J, Ohan V, Pollard MO, et al. Twelve years of SAMtools and BCFtools. GigaScience. 2021;10(2):giab008. doi:10.1093/gigascience/giab008.

27. Derelle R, von Wachsmann J, Mäklin T, Hellewell J, Russell T, Lalvani A, et al. Seamless, rapid and accurate analyses of outbreak genomic data using split k-mer analysis. Genome Res. 2024;34(10):1661–1673. doi:10.1101/gr.279449.124.

28. Croucher NJ, Page AJ, Connor TR, Delaney AJ, Keane JA, Bentley SD, et al. Rapid phylogenetic analysis of large samples of recombinant bacterial whole genome sequences using Gubbins. Nucleic Acids Res. 2015;43(3):e15. doi:10.1093/nar/gku1196.

29. Minh BQ, Schmidt HA, Chernomor O, Schrempf D, Woodhams MD, von Haeseler A, et al. IQ-TREE 2: new models and efficient methods for phylogenetic inference in the genomic era. Mol Biol Evol. 2020;37(5):1530–1534. doi:10.1093/molbev/msaa015.

30. Lewis PO. A likelihood approach to estimating phylogeny from discrete morphological character data. Syst Biol. 2001;50(6):913–925. doi:10.1080/106351501753462876.

31. Hoang DT, Chernomor O, von Haeseler A, Minh BQ, Vinh LS. UFBoot2: improving the ultrafast bootstrap approximation. Mol Biol Evol. 2018;35(2):518–522. doi:10.1093/molbev/msx281.

32. Guindon S, Dufayard JF, Lefort V, Anisimova M, Hordijk W, Gascuel O. New algorithms and methods to estimate maximum-likelihood phylogenies: assessing the performance of PhyML 3.0. Syst Biol. 2010;59(3):307–321. doi:10.1093/sysbio/syq010.

33. Minh BQ, Hahn MW, Lanfear R. New methods to calculate concordance factors for phylogenomic datasets. Mol Biol Evol. 2020;37(9):2727–2733. doi:10.1093/molbev/msaa106.

34. Lanfear R, Hahn MW. The meaning and measure of concordance factors in phylogenomics. Mol Biol Evol. 2024;41(11):msae214. doi:10.1093/molbev/msae214.

35. Robinson DF, Foulds LR. Comparison of phylogenetic trees. Math Biosci. 1981;53(1– 2):131–147. doi:10.1016/0025-5564(81)90043-2.

36. Naser-Khdour S, Minh BQ, Lanfear R. Assessing confidence in root placement on phylogenies: an empirical study using nonreversible models for mammals. Syst Biol. 2022;71(4):959–972. doi:10.1093/sysbio/syab067.

37. Sankoff D. Minimal mutation trees of sequences. SIAM J Appl Math. 1975;28(1):35–42. doi:10.1137/0128004.

38. Camacho C, Coulouris G, Avagyan V, Ma N, Papadopoulos J, Bealer K, et al. BLAST+: architecture and applications. BMC Bioinformatics. 2009;10:421. doi:10.1186/1471-2105-10-421.

39. Hunter JD. Matplotlib: a 2D graphics environment. Comput Sci Eng. 2007;9(3):90–95. doi:10.1109/MCSE.2007.55.

40. Wickham H. ggplot2: elegant graphics for data analysis. 2nd ed. Cham: Springer; 2016. doi:10.1007/978-3-319-24277-4.

41. Yu G, Smith DK, Zhu H, Guan Y, Lam TTY. ggtree: an R package for visualization and annotation of phylogenetic trees with their covariates and other associated data. Methods Ecol Evol. 2017;8(1):28–36. doi:10.1111/2041-210X.12628.

42. Paradis E, Schliep K. ape 5.0: an environment for modern phylogenetics and evolutionary analyses in R. Bioinformatics. 2019;35(3):526–528. doi:10.1093/bioinformatics/bty633.

43. Pedersen TL. patchwork: the composer of plots. R package version 1.3.2. 2019. doi:10.32614/CRAN.package.patchwork.

44. Torres-Cruz J, Van Der Woude MW. Slipped-strand mispairing can function as a phase variation mechanism in Escherichia coli. J Bacteriol. 2003;185(23):6990–6994. doi:10.1128/JB.185.23.6990-6994.2003.

45. Hammerschmidt S, Müller A, Sillmann H, Mühlenhoff M, Borrow R, Fox A, et al. Capsule phase variation in Neisseria meningitidis serogroup B by slipped-strand mispairing in the polysialyltransferase gene (siaD): correlation with bacterial invasion and the outbreak of meningococcal disease. Mol Microbiol. 1996;20(6):1211–1220. doi:10.1111/j.1365-2958.1996.tb02641.x.

46. Pal S, Verma J, Mallick S, Rastogi SK, Kumar A, Ghosh AS. Absence of the glycosyltransferase WcaJ in Klebsiella pneumoniae ATCC13883 affects biofilm formation, increases polymyxin resistance and reduces murine macrophage activation. Microbiology. 2019;165(8):891–904. doi:10.1099/mic.0.000827.

47. Kaszowska M, Majkowska-Skrobek G, Markwitz P, Lood C, Jachymek W, Maciejewska A, et al. The mutation in wbaP cps gene cluster selected by phage-borne depolymerase abolishes capsule production and diminishes the virulence of Klebsiella pneumoniae. Int J Mol Sci. 2021;22(21):11562. doi:10.3390/ijms222111562.

48. Nucci A, Rocha EPC, Rendueles O. Adaptation to novel spatially structured environments is driven by the capsule and alters virulence-associated traits. Nat Commun. 2022;13(1):4751. doi:10.1038/s41467-022-32504-9.

49. Khadka S, Ring BE, Walker RS, Krzeminski LR, Pariseau DA, Hathaway M, et al. Urine-mediated suppression of Klebsiella pneumoniae mucoidy is counteracted by spontaneous Wzc variants altering capsule chain length. mSphere. 2023;8(5):e00288–23. doi:10.1128/msphere.00288-23.

50. Haudiquet M, Le Bris J, Nucci A, Bonnin RA, Domingo-Calap P, Rocha EPC, et al. Capsules and their traits shape phage susceptibility and plasmid conjugation efficiency. Nat Commun. 2024;15(1):2032. doi:10.1038/s41467-024-46147-5.

51. Venturini C, Ben Zakour NL, Bowring B, Morales S, Cole R, Kovach Z, et al. Fine capsule variation affects bacteriophage susceptibility in Klebsiella pneumoniae ST258. FASEB J. 2020;34(8):10801–10817. doi:10.1096/fj.201902735R.

52. Mora-Quilis L, Sanjuán R, Domingo-Calap P. Reversible phenotypic resistance to phage infection via capsule downregulation in Klebsiella pneumoniae. iScience. 2025;28(12):114107. doi:10.1016/j.isci.2025.114107.

53. Beamud B, García-González N, Gómez-Ortega M, González-Candelas F, Domingo-Calap P, Sanjuán R. Genetic determinants of host tropism in Klebsiella phages. Cell Rep. 2023;42(2):112048. doi:10.1016/j.celrep.2023.112048.

54. Choi M, Hegerle N, Nkeze J, Sen S, Jamindar S, Nasrin S, et al. The diversity of lipopolysaccharide O-antigens and capsular polysaccharide K-antigens in invasive Klebsiella pneumoniae isolates in a multi-country collection. Front Microbiol. 2020;11:1249. doi:10.3389/fmicb.2020.01249.

